# Engineering long residence time in a cyclic peptide inhibitor of *Pseudomonas aeruginosa* aminopeptidase PaAP

**DOI:** 10.64898/2026.12.15.774187

**Authors:** Qingtian Gong, Clarissa M. Czekster

## Abstract

*Pseudomonas aeruginosa* secretes an aminopeptidase (PaAP) involved in nutrient acquisition and biofilm maintenance. Previous studies showed that inhibiting PaAP can attenuate virulence and disrupt biofilms through its role in nutrient scavenging and general stress responses. PaAP is one of the most abundantly secreted proteins in biofilms, and therefore inhibitors with prolonged target engagement are needed. Here, *in silico de novo* cyclic peptide binder design failed to generate inhibitors, so we set out to graft increased residence time and stability into an existing rationally designed inhibitor. We analysed its interaction with PaAP by computational and experimental alanine scanning to determine the contributions of individual amino acids to binding, which revealed that fractional enzyme activity and apparent inhibition constants became uncoupled by modifications in the peptide sequence. By surgically introducing the noncanonical amino acid propargylglycine and introducing cyclization via an isopeptide bond, the potency of the peptide inhibitor was improved, abolishing partial inhibition and improving stability. We dissected the binding kinetics of a series of peptides and propose a complex binding mechanism with conformational selection followed by a slow conformational change to yield an extremely stable enzyme-inhibitor complex. The optimized cyclic peptide inhibitor had a residence time longer than 24 hours, with only 17% activity recovery after 24-hour dialysis. These findings provide a framework for the design and characterization of tight binding aminopeptidase and metalloprotease inhibitors, exploiting unique features of noncanonical amino acids and enzyme conformational flexibility.

## Introduction

*Pseudomonas aeruginosa* is an opportunistic Gram-negative pathogen that causes acute and chronic infections, particularly in individuals with cystic fibrosis and compromised immune systems.^1,2^ Treatment of *P. aeruginosa* infections with antibiotics is usually hampered by the intrinsic and acquired antibiotic resistance of *P. aeruginosa*, rapid adaptation to antibiotics, and the formation of biofilms, where slow-growing subpopulations emerge within the extracellular matrix and contribute to antimicrobial tolerance and persistence.^1,3^ Instead of directly eradicating biofilm cells, alternative anti-virulence strategies aim to attenuate pathogenic functions by targeting quorum sensing^4,5^, type III secretion system (T3SS) components ^6^, and extracellular proteases, *e.g.*, alkaline protease (AprA)^7^ and elastase B (LasB)^8,9^.

Within this anti-virulence framework, *Pseudomonas aeruginosa* aminopeptidase (PaAP) is a potential target for inhibitor design due to its roles in cooperative behaviours ^10^ and biofilm maintenance ^11^. PaAP is a zinc-dependent aminopeptidase that removes amino acids from the unstructured N-termini of peptides and proteins.^12^ Proteomics identified PaAP as one of the most abundant extracellular proteins in the biofilm matrix of the *P. aeruginosa* PAO1 strain ^13^, in the cell-free supernatant from stationary-phase planktonic culture of the PA14 strain ^14^, and in a 3D lung epithelial cell infection model with cystic fibrosis isolates^15^. In *P. aeruginosa* PA14, PaAP is a soluble extracellular protein and in association with outer-membrane vesicles.^14,16,17^ Its expression is regulated by sigma factor RpoS^10^, the LasI/LasR quorum sensing system^18^, and a slow-growth-associated transcription factor, SutA ^19^, linking PaAP to multiple pathways associated with the general stress response, particularly under growth-limiting conditions. As a secreted extracellular aminopeptidase, PaAP does not exclusively belong to a single cell. Instead, it is a public good produced by a group of cells within the community to benefit and impact the entire population, particularly due to its involvement in the degradation of protein nutrient sources leading to free amino acids.^10^ PaAP also contributes to cell viability within late-stage biofilms.^20,21^ Therefore, its inhibition can impact nutrient acquisition and fitness of an entire bacterial community.

A blueprint for PaAP inhibition is encoded within the protein itself, as it is secreted as a self-inhibited proenzyme.^22^ The C-terminus of PaAP is cleaved by other proteases to initiate its activation, followed by auto-processing of the cleaved N-terminus.^23^ Moreover, our previous work^21^ revealed that the C-terminus in the proenzyme maintained PaAP in a closed conformation, whereas removal of the C-terminal tail allowed the protein to sample an open conformation, accompanied by an approximately 100-fold increase in turnover number (*k*_cat_). Thus, the C-terminal peptide sequence modified by N-terminal acetylation to prevent degradation by PaAP (Ac-ERWGHDFIK) was repurposed as a peptide inhibitor, exhibiting a submicromolar IC_50_.

Despite this naturally encoded inhibitory sequence, the abundance of secreted proteases with broad substrate specificities poses a challenge to the stability of peptide-based PaAP inhibitors. Additionally, modifications to improve proteolytic stability may also alter the binding and inhibition. To improve the affinity, potency and proteolytic stability of PaAP inhibitors, we systematically investigated the C-terminal peptide scaffold. We identified residues that are critical for peptide recognition and inhibition through alanine scanning and used pre-steady state kinetics to identify factors that contribute to potency. Sequence modification and peptide cyclisation improved inhibitor stability and kinetic properties. Binding kinetics and jump-dilution experiments with enzyme and inhibitor uncovered a three-step binding mechanism, including an initial conformational selection followed by slow isomerization. Our efforts towards an improved peptide inhibitor for PaAP led to a potent inhibitor with a complex binding mechanism and will inform development of inhibitors targeting other metalloenzymes.

## Results and Discussion

### A de novo designed cyclic peptide binder is a weak activator of PaAP

Approaches for d*e novo* protein binder design have accelerated drug development targeting undruggable receptors, enzymes, and peptides.^24^ Although mini-protein binders and peptide-based binders have been designed for over 200 protein targets with the combination of Rosetta, RFdiffusion, and ProteinMPNN, only six of these are enzymes. ^24^ Macrocycle inhibitors have been designed for metalloenzymes ^25–27^ and peptidases ^28^. However, PaAP presents an additional challenge owing to its conformational flexibility, as effective inhibition may require binding to a conformation that can lead to the formation of a stable and inactive enzyme-inhibitor complex.

Structures of PaAP in its self-inhibited form and bound to a cyclic peptide (cyclic-ERWGHDFIK) captured the protein in a closed conformation, while kinetic assays show both enzyme forms to have significantly reduced activity. ^21^ Therefore, we hypothesized that designing binders that stabilise this conformation could generate effective inhibitors. The protein structure of cyclic-ERWGHDFIK bound PaAP (PDB: 8ACK) was used as the receptor to design binders in BoltzGen ^29^. The top 100 designs from 60,000 designs were filtered through a validation pipeline, and four binders were chosen for synthesis and experimental validation. While three designed peptides showed no meaningful inhibition, one binder accelerated the Leu-pNA hydrolysis with an EC_50_ of 65.8 μM. A weaker activation effect was observed in the R194A mutant, indicating that R194 might contribute to the interaction, as seen for the parent inhibitor cyclic-ERWGHDFIK (Figure S2)^21^. The unsuccessful outcome from *de novo* binder design may reflect the challenges of designing functional inhibitor against conformationally dynamic metalloenzymes such as PaAP.

### Alanine scanning reveals determinants of peptide recognition by PaAP

Since *de novo* peptide binder design failed to produce inhibitors of PaAP, we pursued a rational design strategy. Alanine scanning is a well-established method for investigating structure-activity relationships and protein-protein interactions.^30–34^ As experimental alanine scanning can be labour-intensive, several computational approaches have been developed to predict the effects of alanine substitutions on binding. ^27,35–37^ These methods employ diverse prediction strategies, such as machine-learning-based models ^35,38^, binding free-energy estimation ^36,39^, and consensus approaches ^40^. However, predictions remain model-dependent and require experimental validation.

PaAP is self-inhibited by its own C-terminus during secretion. Therefore, a nine amino acid peptide sequence corresponding to its C-terminus (Glu528-Lys536, renumbered as Glu1_pep_-Lys9_pep_) was used for in silico alanine scanning. We first carried out predictions using five computational tools (Figure 1A). Substitution of Trp3_pep_ was consistently predicted to be detrimental to binding by all five models, while Gly4_pep_ was predicted to be a key residue by three models. Only MutaBind2 identified Arg2_pep_ as a key residue. More importantly, these computational models showed limited consensus to distinguish residues with moderate contribution to the interaction. These analyses suggested that although combining prediction from five *in silico* alanine scanning models utilizing different prediction methodologies enhanced the prediction confidence significantly more than any individual prediction tool alone, this approach is still less capable of resolving more moderate contributions to inhibition and requires experimental validation. This limitation agrees with other work where weaker contributors, or “warm spots” are not consistently identified by in silico analysis.^41,42^

**Figure 1.**
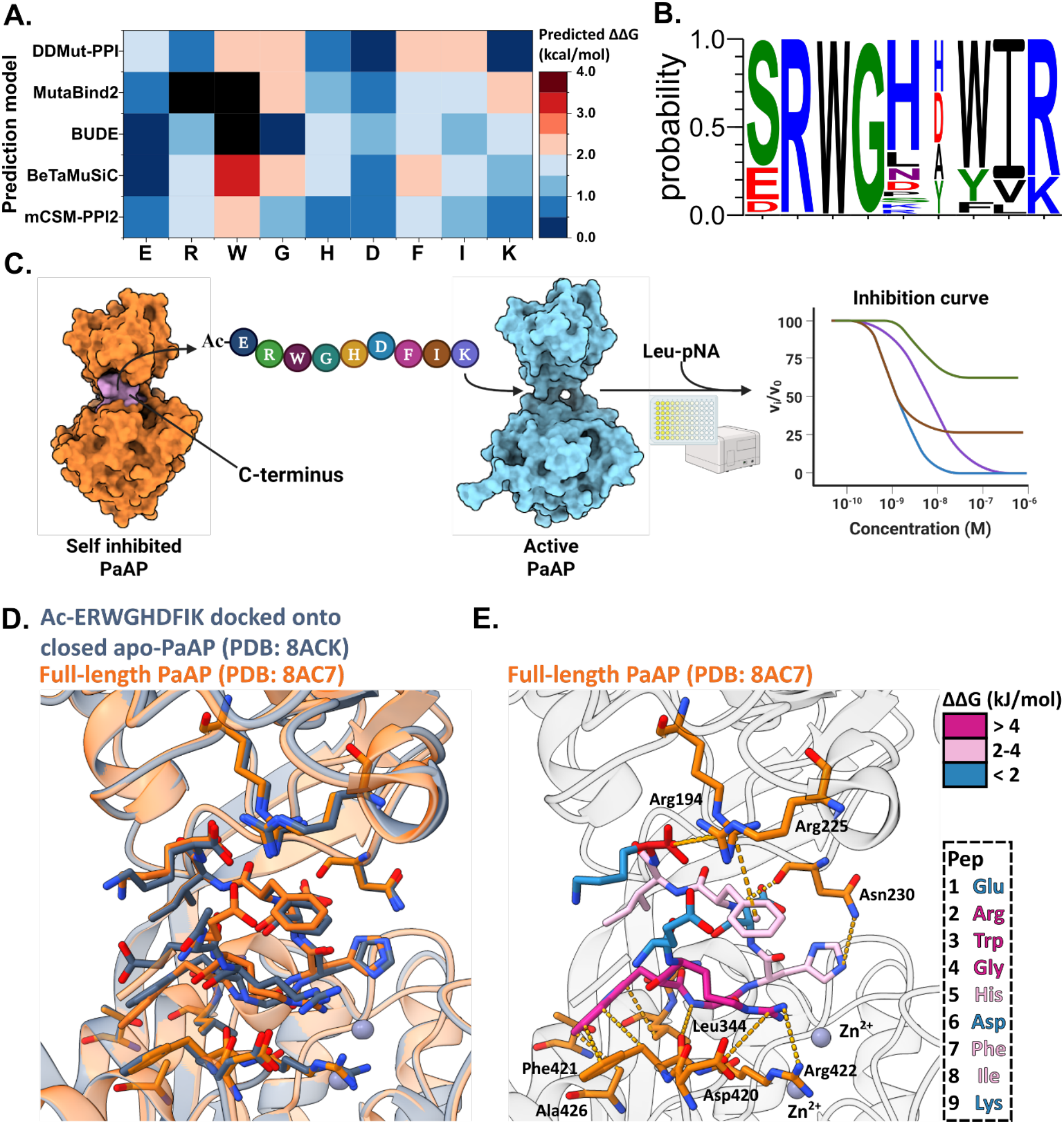
Alanine scanning reveals three key residues contribute to binding and inhibition. (A) Predicted changes in the binding free energy (ΔΔG) from five *in silico* alanine scanning models. A cutoff of 2 kcal/mol is set for qualitative identification of key interacting residues. Substitutions with predicted ΔΔG over 2 kcal/mol are highlighted in shades of red. Residues with ΔΔG below 2 kcal/mol are coloured in shades of blue. (B) WebLogo comparing C-terminal amino acids of PaAP homologues with 60-80% sequence identity. (C) Schematic illustration of the conversion of the self-inhibitory C-terminus of PaAP into a linear peptide inhibitor with an acetylated N-terminus (left), the evaluation of PaAP inhibitors with a Leu-pNA cleavage assay (middle), and representative inhibition profiles, with those in purple and blue showing complete inhibition with different apparent Ki values and those in green and maroon showing partial inhibition (right). (D) Comparison between Ac-ERWGHDFIK docked onto the crystal structure of PaAP (grey, PDB: 8ACK) and the crystal structure of the full-length PaAP (orange; PDB: 8AC7). Zinc ions are shown as grey spheres. (E) Network of interactions between the C-terminus of full-length PaAP and the rest of the protein (PDB: 8AC7). residues with positive ΔΔG values from the experimental alanine scanning are shown in magenta and pale pink in the crystal structure, and those with negative ΔΔG values are shown in blue. ΔΔG values are listed in Table 1. Interactions identified by Protein-Ligand Interaction Profiler (PLIP) are depicted by yellow dashed lines, and PaAP residues participating in interactions are shown in orange. Residue numbering within the peptide and an illustration of ΔΔG values for alanine-substituted peptide inhibitors are shown.

**Table 1.** Apparent inhibition potency and residual activity of alanine-substituted peptide inhibitors. Substituting residues were coloured in purple. Inhibition curves are shown in Figure S3 and Figure S4. The average from three technical replicates was fitted into a quadratic equation (Equation 2), and standard errors for the curve fitting are shown. *K*_i_ values lower than the parent peptide are in bold

| **Name** | **Peptide sequence** | ***K*<sub>i</sub>**<sup>a</sup> **(µM)** | **β** | **ΔΔG<sup>b</sup>(kJ/mol)** |
|---|---|---|---|---|
| Parent | Ac-ERWGHDFIK | 0.12 ± 0.01 | 0.07 ± 0.01 | - |
| Glu1**Ala**<sub>pep</sub> | Ac-**A**RWGHDFIK | **0.06 ± 0.01** | 0.19 ± 0.01 | -1.7 ± 0.1 |
| Arg2**Ala**<sub>pep</sub> | Ac-E**A**WGHDFIK | 2.0 ± 0.2 | 0.58 ± 0.02 | 6.9 ± 0.8 |
| Trp3**Ala**<sub>pep</sub> | Ac-ER**A**GHDFIK | 1.9 ± 0.2 | 0.78 ± 0.01 | 6.9 ± 0.6 |
| Gly4**Ala**<sub>pep</sub> | Ac-ERW**A**HDFIK | 9.7 ± 2.4 | 0.77 ± 0.02 | 11 ± 3 |
| His5**Ala**<sub>pep</sub> | Ac-ERWG**A**DFIK | 0.38 ± 0.04 | 0.16 ± 0.01 | 2.9 ± 0.3 |
| Asp6**Ala**<sub>pep</sub> | Ac-ERWGH**A**FIK | **0.005 ± 0.001** | 0.05 ± 0.01 | -8 ± 2 |
| Phe7**Ala**<sub>pep</sub> | Ac-ERWGHD**A**IK | 0.32 ± 0.05 | 0.57 ± 0.01 | 2.4 ± 0.4 |
| Ile8**Ala**<sub>pep</sub> | Ac-ERWGHDF**A**K | 0.43 ± 0.03 | 0.22 ± 0.01 | 3.2 ± 0.2 |
| Lys9**Ala**<sub>pep</sub> | Ac-ERWGHDFI**A** | 0.11 ± 0.01 | 0.11 ± 0.01 | -0.2 ± 0.1 |
| Parent<sub>-amide</sub> | Ac-ERWGHDFIK**-NH<sub>2</sub>** | 9.7 ± 0.5 | 0.01 ± 0.01 | 9.5 ± 0.5 |
| Lys9**Glu**<sub>pep-amide</sub> | Ac-ERWGHDFI**E-NH<sub>2</sub>** | 0.20 ± 0.02 | 0.43 ± 0.01 | 1.3 ± 0.1 |

<sup>a</sup> Apparent *K*<sub>i</sub> and β were determined by fitting the inhibitory curve to a quadratic equation to account for the residual activity (**Error! Reference source not found.**).
<sup>b</sup> ΔΔG was calculated as the difference between the Gibbs free energy ΔG<sub>peptide\_variant</sub> - ΔG<sub>peptide\_Ac-ERWGHDFIK</sub>.

To investigate the contribution of individual amino acids in the parent peptide to PaAP inhibition, experimental alanine scanning was carried out. Its C-terminus (ERWGHDFIK) was converted into a peptide-based inhibitor through N-terminal acetylation (Ac-ERWGHDFIK) to protect it from degradation by PaAP ^21^, and the effects of alanine substitutions on inhibition were quantified using an activity assay monitoring PaAP-catalysed cleavage of the substrate L-leucine p-nitroanilide (Leu-pNA, Figure 1C). Alanine substitutions at Arg2_pep_, Trp3_pep_, and Gly4_pep_ led to substantially impaired inhibition as well as increased fractional enzyme activity, suggesting that these residues made major contributions to the interaction and inhibition.

To understand the structural basis of the interaction between the peptide and PaAP, we docked Ac-ERWGHDFIK to the closed form of PaAP. The all-atom root-mean-square deviation (RSMD) between the docked peptide and the C-terminus of full-length PaAP (PDB: 8AC7) was 0.64 Å, indicating close structural agreement between the docked inhibitor and the native C-terminus of full-length PaAP (Figure 1D). In the full-length PaAP structure, Trp3_pep_ occupies a hydrophobic pocket formed by L344, F421, and A426. Arg2_pep_ formed an interaction with Asp420 and Arg422. Gly4_pep_, however, does not directly interact with PaAP, but may provide flexibility to the peptide. These three residues were also highly conserved in PaAP homologues with 60-80% sequence identity (Figure 1B), suggesting a potential similar role in self-inhibition during secretion. The C-terminus of full-length PaAP is engaged in an extensive network of polar interactions (Figure 1E), including a salt bridge between its C-terminus and R194 from the PA domain. This key interaction is preserved in the docked model. Amidation of the C-terminal carboxylate (Ac-ERWGHDFIK-NH_2_) decreased the inhibition potency by approximately 80-fold. Moreover, Ac-ERWGHDFIK showed negligible inhibition of the R194A mutant. A carboxylate in the side chain of the C-terminal residue in an amidated peptide could restore the inhibition potency (Ac-ERWGHDFIE-NH_2_, *K*_i_ = 0.2 μM, all values shown on Table 1) but resulted in greater fractional enzyme activity. These data show that C-terminal carboxylic acid is essential for the high inhibition potency.

Several alanine substitution variants exhibited partial inhibition. Quantitatively, partial inhibition can be determined by the inclusion of a term accounting for fractional enzyme activity (β factor in Equation 2 and Table 1) observed at high inhibitor concentrations.^43^ Arg2Ala_pep_, Trp3Ala_pep_ and Gly4Ala_pep_ significantly increased both *K*_i_ and residual activity, while His5Ala_pep_, Phe7Ala_pep_, and Ile8Ala_pep_ reduced the binding affinity by approximately threefold with variable effects on residual activity. Glu1Ala_pep_ and Lys9Ala_pep_ showed comparable apparent *K*_i_ value but showed more pronounced residual activity in comparison to the parent peptide Ac-ERWGHDFIK. By contrast, Asp6Ala_pep_ markedly improved inhibitory potency while maintaining low residual activity, revealing this position to be key for subsequent modifications.

### Propargylglycine leads to a 23-fold increase in inhibition potency

Since Asp6Ala_pep_ led to an improvement in affinity without causing partial inhibition, this position was chosen for further optimization. In the crystal structure of the full-length protein, Arg2_pep_ and Asp6_pep_ are positioned on opposite sides of Ac-ERWGHDFIK (Figure 2A) and interact with the peptidase domain and the PA domain, respectively. We hypothesized that introducing a small steric perturbation at Arg2_pep_ might alter the positioning of the peptide and consequently modulate the contribution of the residue at position 6 to inhibition without significantly attenuating the inhibition.

**Figure 2.**
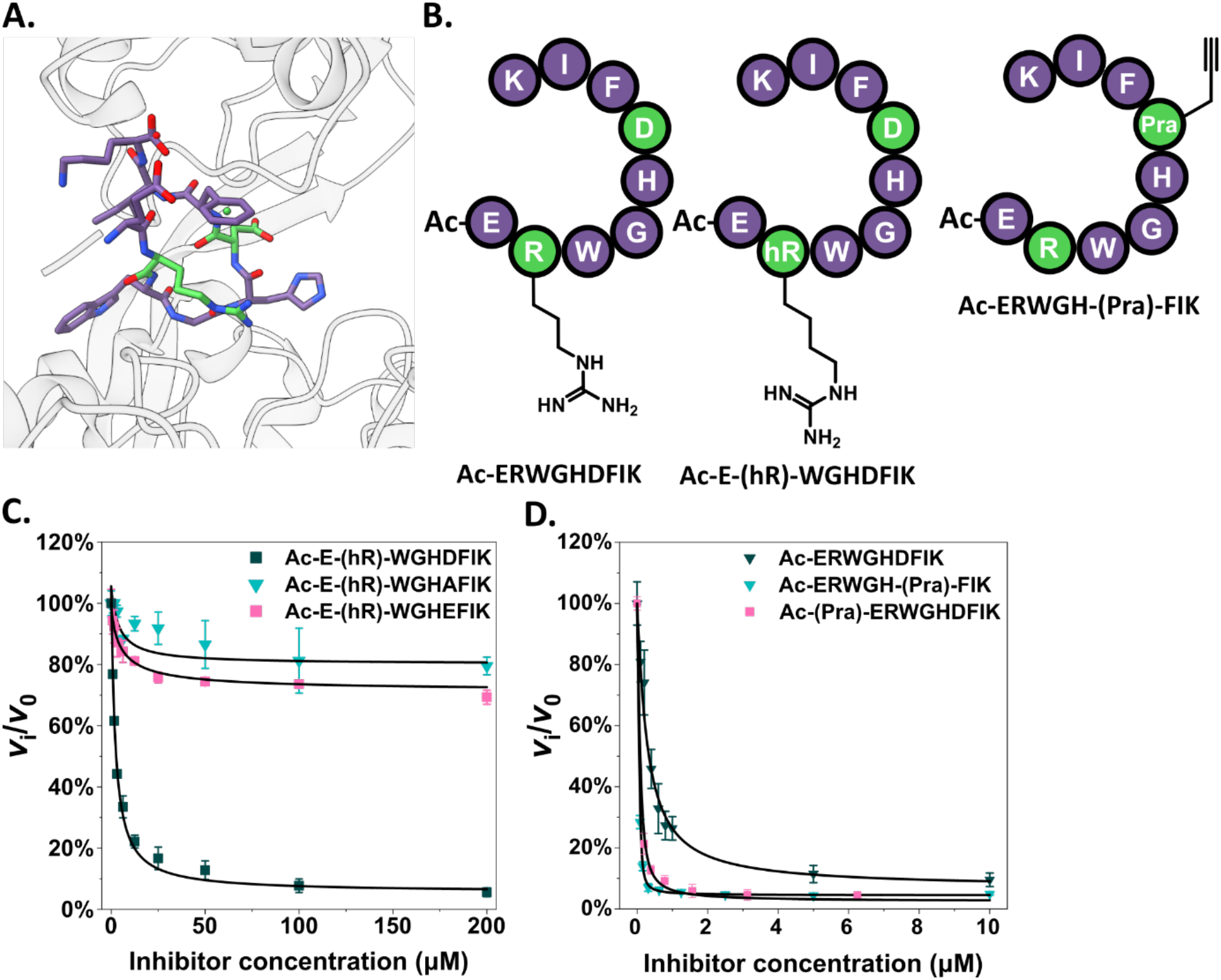
Inhibitors containing propargylglycine bind tightly, while homoarginine is mostly unfavourable. (A) Positioning of Arg2_pep_ and Asp6_pep_ in the crystal structure of the full-length PaAP (PDB: 8ACK). For panels A and B these two residues are shown in light green, and other residues are coloured purple. (B) Diagram of Ac-ERWGHDFIK, Ac-E-(hR)-WGDHFIK, and Ac-ERWGH-(Pra)-FIK. The chemical structures of the side chain of arginine and two non-canonical amino acids, homoarginine (hR) and propargylglycine (Pra) are shown. (C-D) Inhibition curves of (C) Ac-E-(hR)-WGHDFIK, Ac-E-(hR)-WGHAFIK, and Ac-E-(hR)-WGHEFIK as well as (D) Ac-ERWGHDFIK, Ac-ERWGH-(Pra)-FIK, and Ac-(Pra)-ERWGHDFIK. All data were fitted with a quadratic equation (Equation 2). Data are shown as average and standard deviation of three technical replicates.

To test this hypothesis, Arg2_pep_ was replaced with homoarginine (hR), which contains an additional methylene group in the side chain. (Figure 2B) The peptide (Ac-E-(hR)-WGHDFIK) retained inhibition to PaAP but exhibited reduced apparent inhibitory potency with Ac-ERWGHDFIK. However, grafting Asp6Ala_pep_ into this peptide (Ac-E-(hR)-WGH<u>A</u>FIK) significantly increased residual activity, converting Asp6_pep_ to an essential residue for full inhibition. Similarly, extending the aspartic acid side chain by one methylene group to a glutamic acid (Ac-E-(hR)-WGH<u>E</u>FIK) substantially reduced the binding affinity and led to pronounced partial inhibition, indicating a clear linkage between positions 2 and 6, and overall intolerance to bulkier groups in both positions. (Figure 2C)

Because Asp6Ala_pep_ increased the inhibition potency, we hypothesized that a hydrophobic residue with an intermediate side-chain size might be favoured at this position. Thus, the noncanonical amino acid propargylglycine (Pra) was selected to replace Asp6_pep_. The peptide (Ac-ERWGH-(Pra)-FIK) exhibited a 23-fold improvement in apparent inhibition potency with low residual activity (Figure 2D and Table 2). Propargylglycine could also allow conjugation of fluorophores via an azide-alkyne click reaction to enable future visualization of the spatial distribution of PaAP. To convert the parent peptide (Ac-ERWGHDFIK) into a fluorescence probe, a propargylglycine residue was also introduced to the N-terminus, and the resulting peptide improved the apparent binding energy by 4.4 kJ/mol, potentially owing to favourable hydrophobic interaction near the N-terminus of the peptide, where Ile527 is positioned in the crystal structure in Figure 1E. Although the click reaction product could be detected by LC-MS (Figure S5), the fluorophore may impact inhibition, and no further tests were carried out with this peptide conjugate.

**Table 2.**
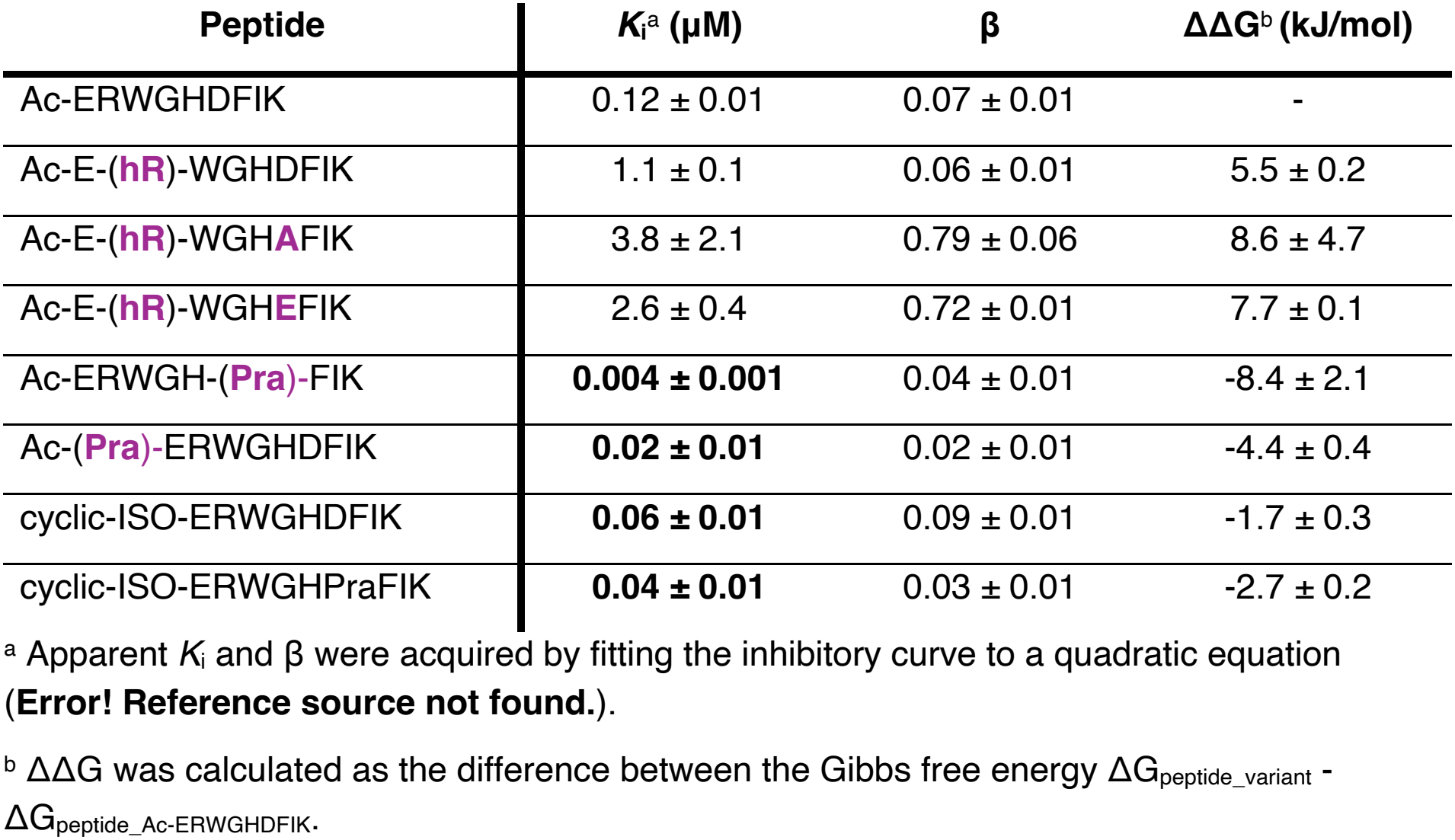
Apparent inhibition potency and residual activity of peptide variants containing homoarginine or propargylglycine. Substituted residues are coloured purple. Values are shown as fitted parameters ± standard error from three technical replicates. Inhibition curves are shown in Figure 2C&D and Figure S8. *K*_i_ values lower than the parent peptide are in bold.

### Cyclization of Ac-ERWGHPraFIK improved stability and maintained inhibition

During infection, *P. aeruginosa* secretes several proteases and peptidases to degrade host proteins and immune factors into peptides and amino acids. These proteases contribute to bacterial growth, virulence, and suppress immune responses.^2,44^ Such extracellular proteolytic activities pose a major challenge to the stability of potential peptide therapeutics. Elastase B (LasB) is one of the most abundant proteases secreted by *P. aeruginosa*^45,46^, and it preferentially cleaves peptide bonds with glycine at the P1 position and leucine or phenylalanine at the P1’ position. Since these amino acids are present in the sequence of the parent peptide, improving the stability of peptide-based inhibitors is desirable.

Therefore, the stability of several peptides was tested in cell-free culture supernatants from a *P. aeruginosa* strain lacking PaAP (ΔPaAP) growing in stationary phase. While the half-life of Ac-ERWGHDFIK and Ac-(Pra)-ERWGHDFIK was approximately 1 hour under these conditions, Ac-ERWGHAFIK and Ac-ERWGH-(Pra)-FIK were much less stable (Fig. 3A). To optimize peptide stability, cleavage sites of these candidates were determined by monitoring the formation and relative abundance of peptide fragments corresponding to single cleavage events (Figure S6).

**Fig. 3.**
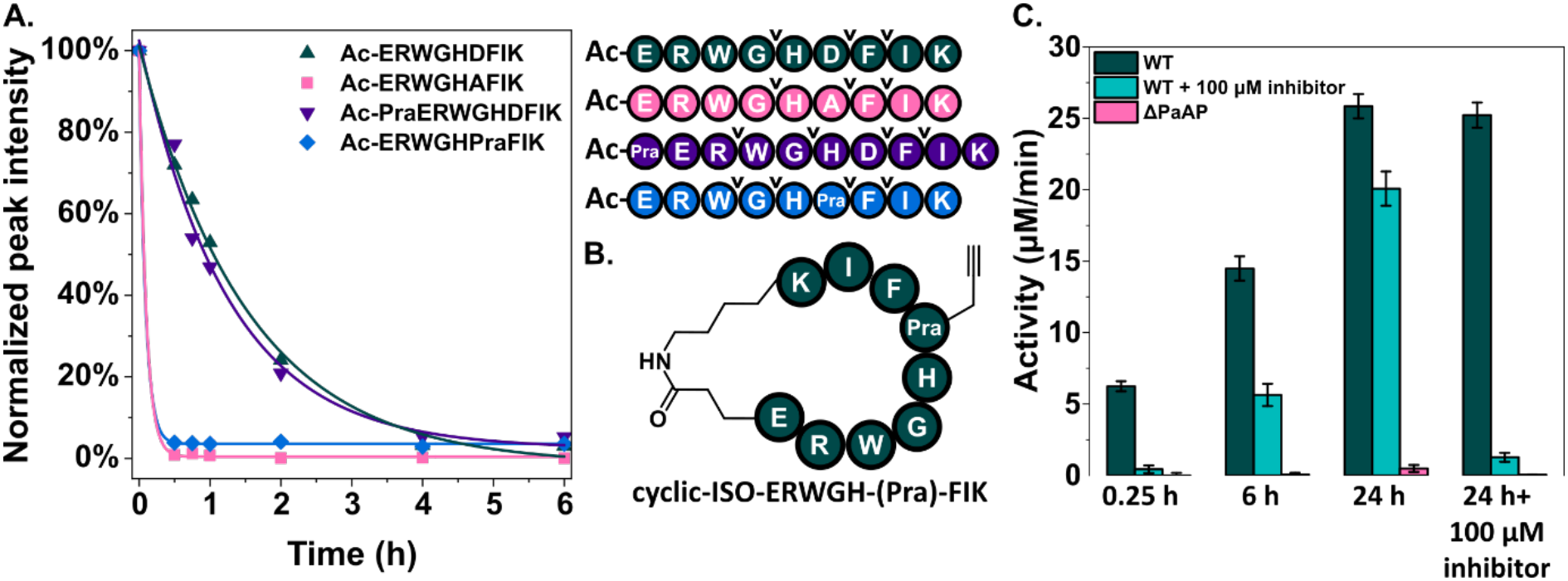
Proteolytic degradation of peptides and functional stability of cyclic peptide inhibitors. (A) Evaluation of peptide stability in the cell-free culture supernatant of the ΔPaAP strain. Relative peptide abundance (scatter plot) was determined by integrating peak areas from Selected Ion Recording (SIR) LC-MS chromatograms for each respective peptide over 6 h of incubation at room temperature, and the half-life of each peptide was determined by fitting data to **Error! Reference source not found.** (fitted values reported in Table S3).

Putative cleavage sites were inferred from the detected fragmented peptide ions and depicted by arrowheads (*m/z* values for each SIR channel are listed on Table S2, and chromatograms are shown in Figure S6). (B) Diagram of cyclic-ISO-ERWGHPraFIK. The peptide is cyclized via an isopeptide bond between Glu1_pep_ and Lys9_pep_. (C) Functional stability was accessed by monitoring PaAP activity with cyclic-ISO-ERWGHPraFIK in the culture supernatant of the WT strain. Functional stability is determined by the recovery of PaAP activity after an incubation at room temperature. Supernatant of the ΔPaAP strain from an overnight culture in LB was used as a negative control for aminopeptidase activity. Error bars represent the standard deviation of three biological replicates with two technical replicates for each.

In the cell-free culture supernatant, the parent peptide and Asp6Ala_pep_ were cleaved after Gly4_pep_ on either side of Phe7_pep_ (Figure 3A), which is consistent with the preferred cleavage sites of LasB. ^14^ A similar cleavage pattern was observed for Ac-ERWGHPraFIK in mature biofilm culture with an additional cleavage site identified between Trp3_pep_ and Gly4_pep_. (Figure S7) Several linear peptide inhibitors were designed to avoid these cleavage sites by introducing non-canonical amino acids or D-amino acids at positions adjacent to the cleavage sites; however, none retained comparable inhibition (Table S4).

As an alternative strategy, we hypothesized that cyclizing ERWGHPraFIK via an isopeptide bond between Glu1_pep_ and Lys9_pep_ could improve stability while maintaining inhibition. (Figure 3B) The resulting inhibitor, cyclic-ISO-ERWGHPraFIK, exhibited an apparent inhibition constant of 39 ± 3 nM and residual activity of 3% ± 1% against PaAP (Table 2). Although the stability of linear peptides could be readily monitored by LC-MS, this peptide could not reliably be identified in the culture supernatant. Instead, an activity-based assay was used to evaluate the inhibitory effect of cyclic peptide as a proxy for functional stability. The absence of aminopeptidase activity in the culture supernatant of ΔPaAP strain indicated that PaAP was likely to account for most of the detectable Leu-pNA hydrolysis under these conditions and therefore supporting the use of this assay to determine PaAP activity in cell cultures (Figure 3C). Following incubation at room temperature, PaAP activity recovered to 39.2% and 77.8% of the uninhibited control after 6 h and overnight, respectively. The addition of fresh cyclic-ISO-ERWGHPraFIK after 24 h restored the inhibition, and therefore this recovery is not due to the loss of binding capability of PaAP but instead is consistent with progressive degradation or inactivation of peptide inhibitor in the cell-free supernatant.

### Differences in residual activities are not captured by apparent *K*_i_ measurements

During alanine scanning and inhibitor optimization, several peptide inhibitors with similar apparent *K*_i_ values show remarkably different residual activities (Figure 4A). Although a positive correlation was observed between the fractional enzyme activity (β) and the apparent inhibition constant, two inhibitors, Phe7Ala_pep_ and Glu1Ala_pep_, deviated from this trend. Particularly, these two inhibitors have much higher residual activities than expected from their apparent K_i_ values, suggesting that the apparent Ki values alone does not fully describe the inhibition potency of these peptides (Figure 4B).

**Figure 4.**
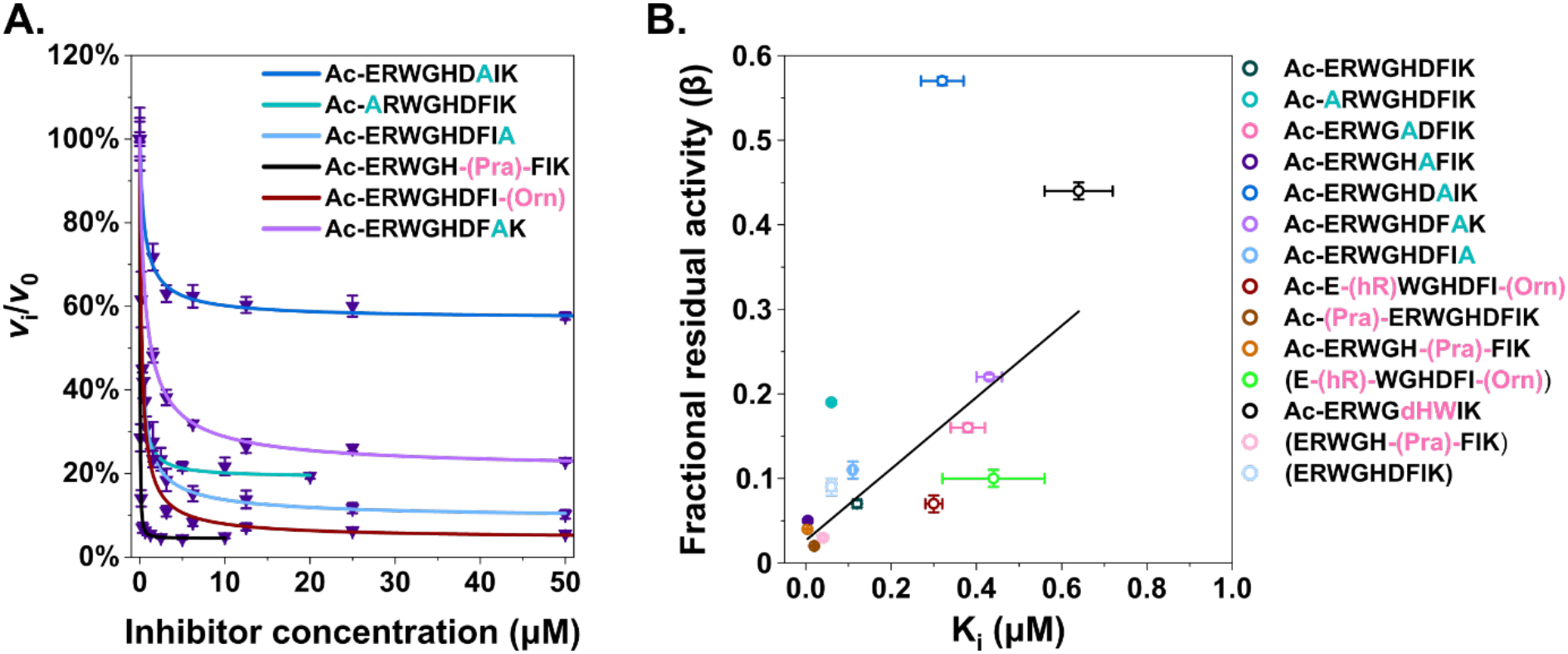
The apparent inhibition constant is correlated with partial inhibition and residual activity. (A) Inhibition curves of peptide inhibitor variants with similar apparent inhibition constants but different residual activities. The curves were fitted to a quadratic equation (Equation 2), and the fractional enzyme activity was described by the fitted parameter β. (B) The plot of fractional enzyme activity (β) versus the apparent inhibition constant (*K*_i_). A positive linear relationship (black line) was observed when the two outliers Phe7Ala_pep_ (Ac-ERWGHD<u>A</u>IK) and Glu1Ala_pep_ (Ac-<u>A</u>RWGHDFIK) were excluded from the regression.

We hypothesized that distinct binding kinetics may contribute to the observed differences in residual activity. To characterise the interactions between PaAP and peptide inhibitors, a stopped-flow spectrofluorometer was used to monitor changes in intrinsic tryptophan fluorescence upon inhibitor binding. PaAP contains four tryptophan residues, three of which (Trp140, Trp254, and Trp494) are located away from the binding site, whereas Trp336 is located near the inhibitor binding site and likely to undergo changes in the local environment upon inhibitor binding. Most peptides are tight-binding inhibitors containing one tryptophan residue which can lead to inner filter effects if used at high concentrations. Therefore, pseudo-first order conditions could not be satisfied, precluding analysis by analytical fitting. Instead, data were fitted by numerical integration using KinTek Explorer^47^. Linear peptides yielded data that fitted well into a one-step binding model as depicted on the central scheme of Figure 5A.

**Fig. 5.**
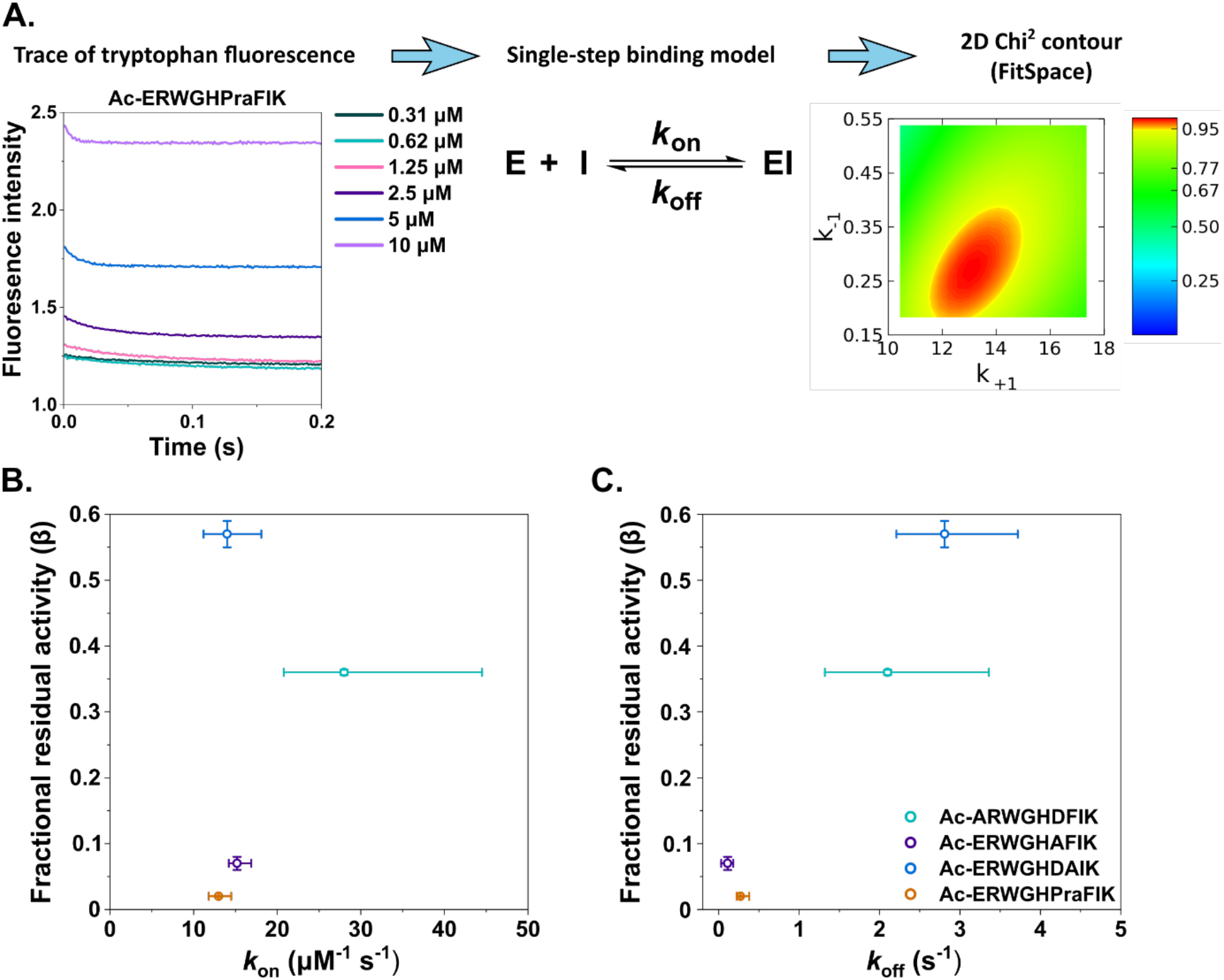
The dissociation rate constant is related to the high residual activity of some linear peptides. (A) Scheme for determining the binding kinetics of PaAP-inhibitor interaction by monitoring changes in tryptophan fluorescence in a stopped-flow apparatus. The formation of the EI complex was observed from the decrease in tryptophan fluorescence (raw data for one representative experiment shown on the left). Data are imported into KinTek Explorer (version 11.1.1) to determine *k*_on_ and *k*_off_ using a one-step binding model (middle), where *k*_on_ and *k*_off_ are the association and dissociation rate constants, respectively. The best fitted value for each rate constant and its lower and upper confidence boundaries was evaluated from FitSpace error analysis with a Chi^2^ threshold over 0.95. A representative FitSpace confidence contour plot (right) shows the dependence of the Sum of Squared Errors (SSE – shown from red (high) to blue (low) on the colour bar) on *k*_on_ and *k*_off_. The red regions represent the best fit to the absolute minimum Chi^2^, marking the region where parameters match the experimental data within the set Chi^2^ threshold. (B-C) Relationship between residual activity and the fitted (B) association rate constants and (C) dissociation rate constants for four inhibitors with similar apparent *K*_i_ values. Figure legends for panel B and C are shared and depicted in panel C.

Among the linear peptide inhibitors examined in stopped-flow spectrofluorometer, Glu1Ala_pep_ and Phe7Ala_pep_ show substantially higher dissociation rate constants (*k*_off_) than the other inhibitors, but no clear relationship was observed between the association rate constant (*k*_on_) and the residual activity (Figure 5B&C and Table 3). This is consistent with the general concept whereby inhibition potency alone cannot be inferred from affinity under equilibrium conditions, particularly when dissociation happens at a timescale comparable to the turnover of the functional assay.^48,49^

**Table 3.** Binding kinetics of inhibitors to the free enzyme. Fluorescence data from the stopped-flow were fitted to a one-step binding model using KinTek Explorer (Figure 5A). Best fitted values are shown as mean ± standard error from three different experiments. Lower and upper boundaries were determined using FitSpace contours with a Chi^2^ threshold of 0.95. (Figure S9)

| **Inhibitor** | **Rate constant** | **Best fitted value** | **Lower boundary** | **Upper boundary** |
|---|---|---|---|---|
| Ac-ERWGHDAIK | *k*<sub>on</sub> (µM<sup>-1</sup> s<sup>-1</sup>) | 14.0 ± 0.3 | 11.2 | 18.1 |
|  | *k*<sub>off</sub> (s<sup>-1</sup>) | 2.8 ± 0.1 | 2.2 | 3.7 |
| Ac-ARWGHDFIK | *k*<sub>on</sub> (µM<sup>-1</sup> s<sup>-1</sup>) | 28.0 ± 1.0 | 20.8 | 44.5 |
|  | *k*<sub>off</sub> (s<sup>-1</sup>) | 2.1 ± 0.1 | 1.3 | 3.6 |
| Ac-ERWGHAFIK | *k*<sub>on</sub> (µM<sup>-1</sup> s<sup>-1</sup>) | 15.2 ± 0.2 | 14.2 | 16.9 |
|  | *k*<sub>off</sub> (s<sup>-1</sup>) | 0.1 ± 0.1 | 0.03 | 0.2 |
| Ac-ERWGHPraFIK | *k*<sub>on</sub> (µM<sup>-1</sup> s<sup>-1</sup>) | 13.0 ± 0.1 | 11.8 | 14.5 |
|  | *k*<sub>off</sub> (s<sup>-1</sup>) | 0.3 ± 0.1 | 0.2 | 0.4 |

### Cyclic-ISO-ERWGHPraFIK has very long residence time

Under physiological conditions, inhibitor concentrations could decrease substantially through dilution, diffusion, and clearance. To investigate the timing of PaAP inhibition by cyclic-ISO-ERWGHPraFIK and cyclic-ISO-ERWGHDFIK, the enzyme was first preincubated with each inhibitor, followed by dialysis and measurement of enzymatic activity to determine activity recovery (**Error! Reference source not found.**A). We tested different pre-incubation times, and those exceeding 30 minutes did not further decrease enzyme activity after a 100-fold jump dilution (Figure 6**Error****! Reference source not found.**B&C). After a 30-minute pre-incubation with cyclic peptide inhibitors, PaAP was dialyzed overnight, resulting in recovery of 17% and 42% of the activity of untreated control for cyclic-ISO-ERWGHPraFIK and cyclic-ISO-ERWGHDFIK, respectively. (**Error! Reference source not found.**D&E) Based on the activity recovery measurements, the residence time of cyclic-ISO-ERWGHDFIK was estimated to be approximately 3.4 h, whereas cyclic-ISO-ERWGHPraFIK exhibited long-lasting inhibition, with an estimated residence time exceeding 24 h. (Figure 6F)

**Fig. 6.**
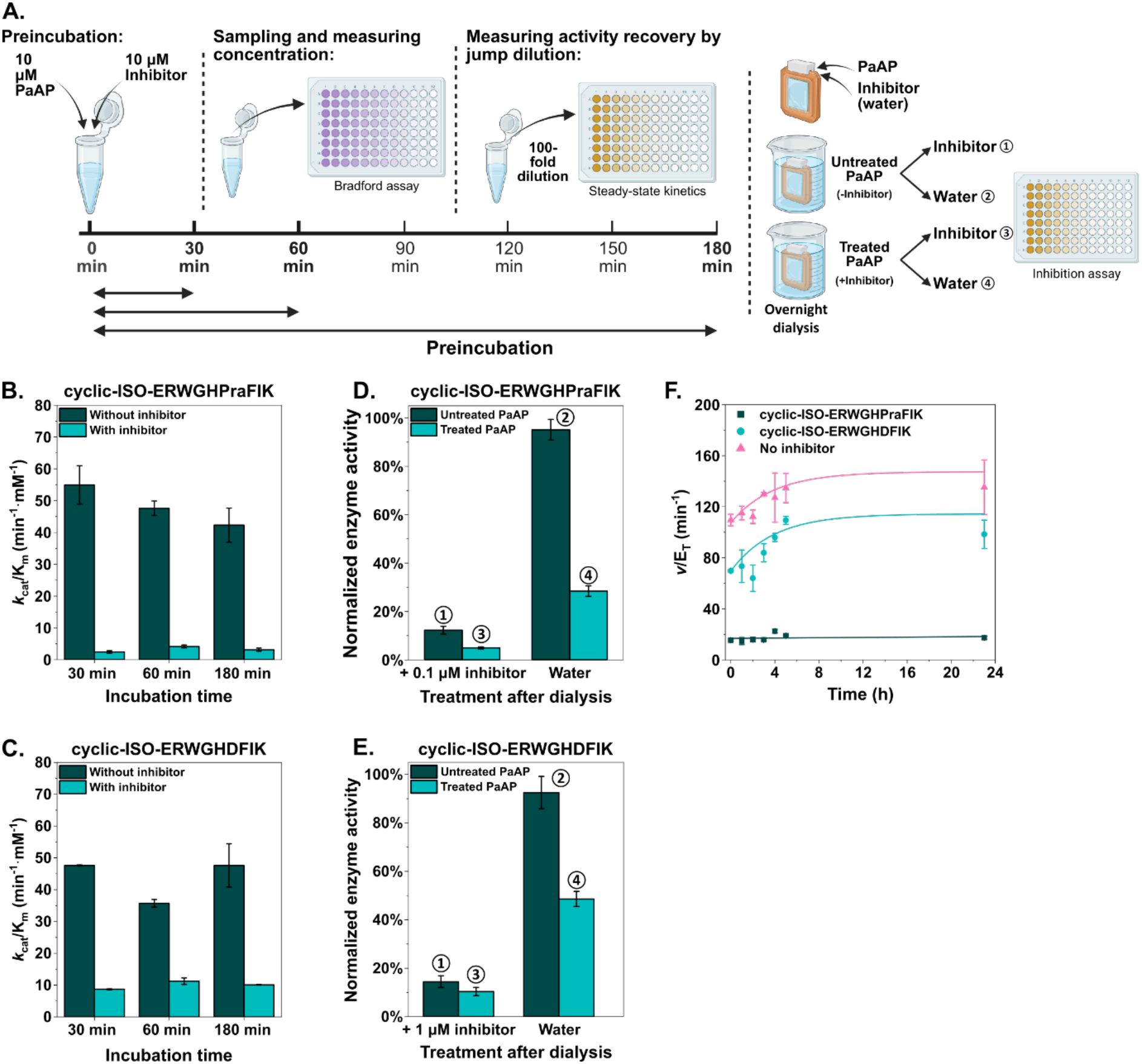
Cyclic-ISO-ERWGHPraFIK shows low activity recovery after overnight dialysis. (A) Diagram summarizing the jump dilution and dialysis experiments in panel B-E. Left: PaAP was preincubated with peptide inhibitors for different durations before a 100-fold dilution into reaction buffer to measure residual activity (panels B and C). Right: Following inhibitor preincubation, PaAP was subjected to dialysis, and enzymatic activity was measured to determined recovery. (Panel D-F) (B&C) Catalytical efficiency (*k*_cat_/K_M_) of PaAP following dialysis was determined after preincubation with (B) cyclic-ERWGHPraFIK or (C) cyclic-ERWGHDFIK. Protein concentrations after preincubation were determined by the Bradford assay using BSA as standard (Figure S10). (D&E) Normalized reaction rate of PaAP following overnight dialysis and subsequent addition of fresh inhibitor to distinguish persistence of inhibition from irreversible loss of enzymatic activity. Following an overnight dialysis of both treated and untreated PaAP, fresh cyclic peptide inhibitor was added to previously inhibited PaAP (③) and uninhibited controls (①), followed by 30 minutes of incubation before activity measurement. Water was added instead to the corresponding control samples (② and ④). PaAP activity was measured with 2 mM Leu-pNA and normalised to the activity of untreated PaAP without additional inhibitors. All experiments were performed with three technical replicates using two biological replicates. (F) Recovery of PaAP activity during a 24-hour dialysis. Samples were collected from the dialysis bag after 1, 2, 3, 4, 5, and 22 h of dialysis, and Leu-pNA hydrolysis activity (*v*/E_T_) was determined after a 100-fold dilution into reaction buffer with 2 mM Leu-pNA. Protein concentration was measured by Bradford assay using BSA as standard. All experiments were conducted with three technical replicates.

The residual free inhibitor concentration following dialysis was estimated to be 8 nM. After a 100-time dilution into the reaction buffer containing excess substrate, this concentration should only result in negligible inhibition. Therefore, the presence of residual free inhibitor alone cannot explain the continued inhibition after dialysis.

We considered alternative reasons that could be leading to the observed prolonged inhibition. We examined whether the low recovery after dialysis was due to irreversible protein denaturation. Addition of fresh inhibitor to both previously treated and untreated PaAP following dialysis produced comparable degrees of inhibition (Figure 6**Error****! Reference source not found.**D&E and calculated inhibitory effects in Table S5), suggesting that the active enzyme remained susceptible to inhibition. Furthermore, covalent inhibition was deemed unlikely, as no PaAP adducts were observed by mass spectrometry (Figure S11).

### Cyclic peptides bind via a conformational selection followed by induced-fit mechanism

To observe slower conformational changes, binding kinetics experiments monitoring longer timeframes were carried out with cyclic peptide inhibitors (Figure **Error! Reference source not found.**A&B). Data for the cyclic peptide inhibitors show more than one transient, suggesting that a more complex binding mechanism was taking place. Previously, the crystal structures of cyclic-ISO-ERWGHDFIK-bound PaAP and inhibitor-free PaAP suggested the enzyme can adopt an open, inhibitor-free state or a closed, inhibitor-bound state.^21^ The mechanistic reasons underlying the conformational flexibility of PaAP were further investigated kinetically to determine whether the presence of different forms of enzyme in equilibrium (conformational selection) and/or occurring after inhibitor binding (induced fit) were taking place.^50^

Because concentrations of inhibitor higher than 5 μM produced background noise from the peptide inhibitors as they also contain tryptophan residues (Figure S12), measurements were performed using comparable enzyme and inhibitor concentrations. Under these conditions, pseudo-first order conditions are not satisfied, preventing data analysis by analytical fitting.^50^ Therefore, we analysed these data numerically using KinTek Explorer.^50^ Several kinetic models were evaluated, and we discarded models that 1- possessed global fits with large deviations from the experimental data (“Chi by eye” – where Chi^2^ is the sum of squared residuals divided by the variance of the experimental data)^51^, 2- had values for reduced Chi^2^ (Chi^2^/DoF, DoF = degrees of freedom) which deviated from 1 by more than 10%, and −3 had simulated amount of enzyme species in equilibrium which did not reflect the residual activity in preincubation experiments.^51^ Finally, accepted models yielded well constrained fits with clear boundaries in FitSpace error analysis (Fig. 7D, red regions in the contour plots).

**Figure 7.**
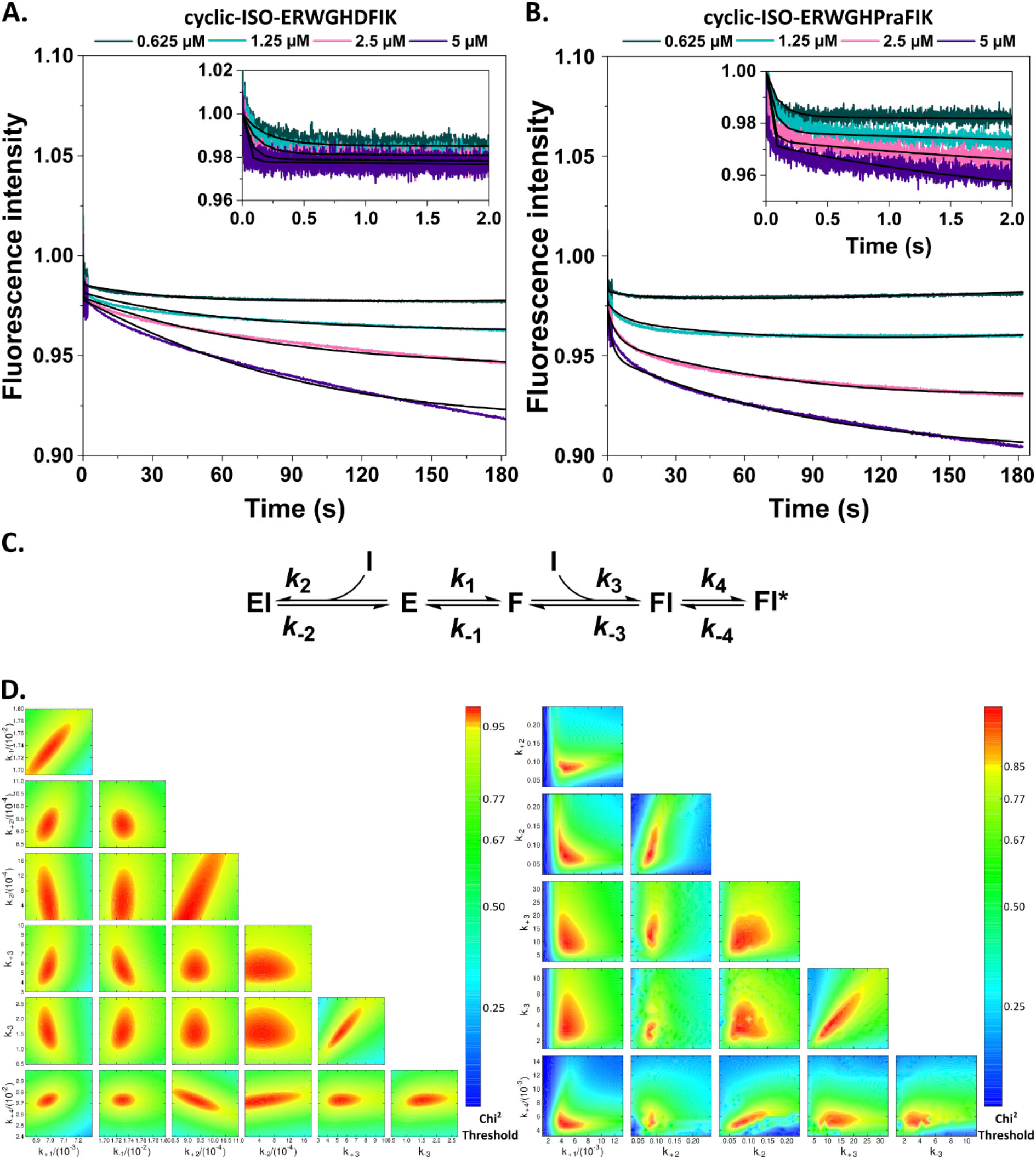
Cyclic peptides bind to one form of PaAP with higher affinity. Stopped-flow fluorescence traces and globally fitted curves for (A) cyclic-ISO-ERWGHDFIK and (B) cyclic-ISO-ERWGHPraFIK. Fluorescence traces were vertically offset for visualisation. Intrinsic tryptophan fluorescence was monitored for 180 seconds after mixing of enzyme and inhibitor with a stopped-flow apparatus. Data are the average of three independent measurements. Globally fitted curves are shown in black. The inset shows the first 2 seconds of the binding reactions. (C) Kinetic model used for global fitting of data with a concentration series from long (180s s) and short (2 s) binding experiments. The model involves a conformational selection step between two enzyme states, E and F, governed by the forward and reverse rate constants, *k*_1_ and *k*_-1_, respectively. The inhibitor can bind to the high-affinity state F, with association and dissociation rate constants *k*_3_ and *k*_-3_, followed by a conformational change governed by *k*_4_ and *k*_-4_ to form the stable complex FI*. The inhibitor can also bind to the low-affinity state E, with association and dissociation rate constants *k*_2_ and *k*_-2_. (D) FitSpace contour plots using KinTek Explorer, with normalised Chi^2^ threshold of 0.95 for cyclic-ISO-ERWGHDFIK and 0.85 for cyclic-ISO-ERWGHPraFIK. When calculating the FitSpace for cyclic-ISO-ERWGHPraFIK, *k*_1_ and *k*_-1_ were linked as their ratio could be determined with greater precision than each parameter in isolation.

Figure 7C depicts the model that best described the binding of cyclic-ISO-ERWGHDFIK and cyclic-ISO-ERWGHPraFIK to PaAP. We used the residence time calculated from the activity recovery after dialysis (Figure 6F) as a fixed value for *k_-_*_4_ for both inhibitors. With this constraint, data fitted with well-constrained boundaries for all other kinetic parameters. (Figure 7D and Table 4) A 5-minute simulation of 10 μM enzymes with 10 μM cyclic-ISO-ERWGHPraFIK predicted that approximately 15% of total enzyme remains unbound, in close agreement with the residual activity observed in our 5-minute preincubation experiment (Figure S13). Simplifying the model by removing the FI-to-FI* conformational change, the binding to E, or the conformational selection step resulted in poorer fit to the experimental fluorescence traces or predictions inconsistent with the preincubation results (Table S6 and Figure S14). Together, these data support the proposed multistep model (Figure 7C) as a plausible mechanism for cyclic peptide binding to PaAP.

**Table 4.** Microscopic kinetic parameters from the global fit with the model in Scheme 1. For cyclic-ISO-ERWGHPraFIK, *k*_1_ and *k*_-1_ are linked in the global fit due to the strong correlation between *k*_1_ and *k*_-1_ in FitSpace. Lower and upper confidence boundaries of each parameter were estimated using FitSpace analysis. A Chi^2^ threshold of 0.95 or 0.85 was used for cyclic-ISO-ERWGHDFIK and cyclic-ISO-ERWGH-Pra-FIK, respectively. The reverse rate constant *k*_-4_ was fixed using the residence time estimated from the activity recovery followed dialysis experiment (Figure 6F). Values in grey are likely not part of the main flux, as they are extremely slow.

| ***cyclic-ISO-ERWGHDFIK*** |  |  |  |
| **Parameters** | **Best fitted value** | **Lower boundary** | **Upper boundary** |
|---|---|---|---|
| *k*<sub>1</sub> (s<sup>-1</sup>) | 0.0070 ± 0.0001 | 0.0068 | 0.0072 |
| *k*<sub>-1</sub> (s<sup>-1</sup>) | 0.017 ± 0.001 | 0.017 | 0.018 |
| *k*<sub>2</sub> (*µ*M<sup>-1</sup>·s<sup>-1</sup>) | 0.00093 ± 0.00001 | 0.0008 | 0.0010 |
| *k*<sub>-2</sub> (s<sup>-1</sup>) | 0.00060 ± 0.00001 | 0.00005 | 0.0018 |
| *k*<sub>3</sub> (*µ*M<sup>-1</sup>·s<sup>-1</sup>) | 5.3 ± 0.1 | 3.7 | 7.8 |
| *k*<sub>-3</sub> (s<sup>-1</sup>) | 1.5 ± 0.1 | 1.0 | 2.4 |
| *k*<sub>4</sub> (s<sup>-1</sup>) | 0.027 ± 0.001 | 0.027 | 0.028 |
| *k*<sub>-4</sub> (s<sup>-1</sup>) | 0.000081 | N/A – value fixed at best fitted value |  |
| ***cyclic-ISO-ERWGHPraFIK*** |  |  |  |
| **Parameters** | **Best fitted value** | **Lower boundary** | **Upper boundary** |
| *k*<sub>1</sub> (s<sup>-1</sup>) | 0.004 ± 0.001 | 0.0034 | 0.0075 |
| *k*<sub>2</sub> (*µ*M<sup>-1</sup>·s<sup>-1</sup>) | 0.083 ± 0.001 | 0.0643 | 0.106 |
| *k*<sub>-2</sub> (s<sup>-1</sup>) | 0.078 ± 0.001 | 0.0499 | 0.156 |
| *k*<sub>3</sub> (*µ*M<sup>-1</sup>·s<sup>-1</sup>) | 9.8 ± 0.1 | 5.4 | 22 |
| *k*<sub>-3</sub> (s<sup>-1</sup>) | 3.8 ± 0.1 | 2.0 | 8.0 |
| *k*<sub>4</sub> (s<sup>-1</sup>) | 0.0049 ± 0.0001 | 0.00396 | 0.00881 |
| *k*<sub>-4</sub> (s<sup>-1</sup>) | 0.000012 | N/A – value fixed at best fitted value |  |

We propose that conformational selection occurs, but the peptide inhibitor can bind to both enzyme forms with distinct kinetic profiles. The binding to one of these forms leads to a conformational change, which is practically irreversible in the time frame of the stopped flow experiment, ultimately trapping the enzyme in a complex with inhibitor.

Recent work has highlighted the importance of conformational selection, either independently or in combination with induced fit.^52^ By analysing reaction flux in complex kinetic sequences, Hammes et al proposed cases where a mechanism can be dominated by a conformational selection pathway at low ligand concentration but instead by induced fit at high ligand concentrations.^53^ Here, we propose a different scenario where pre-incubation with inhibitor leads to flux towards a stable enzyme form to which inhibition is virtually irreversible, and induced fit determines flux (Figure 8). In the presence of high concentrations of substrates, however, the slow interconversion towards the high affinity form of PaAP to inhibitors limits inhibition, given that small substrates are likely to bind to both enzyme forms with comparable affinity, while the inhibitor might preferentially bind to the less abundant enzyme form.

**Fig. 8.**
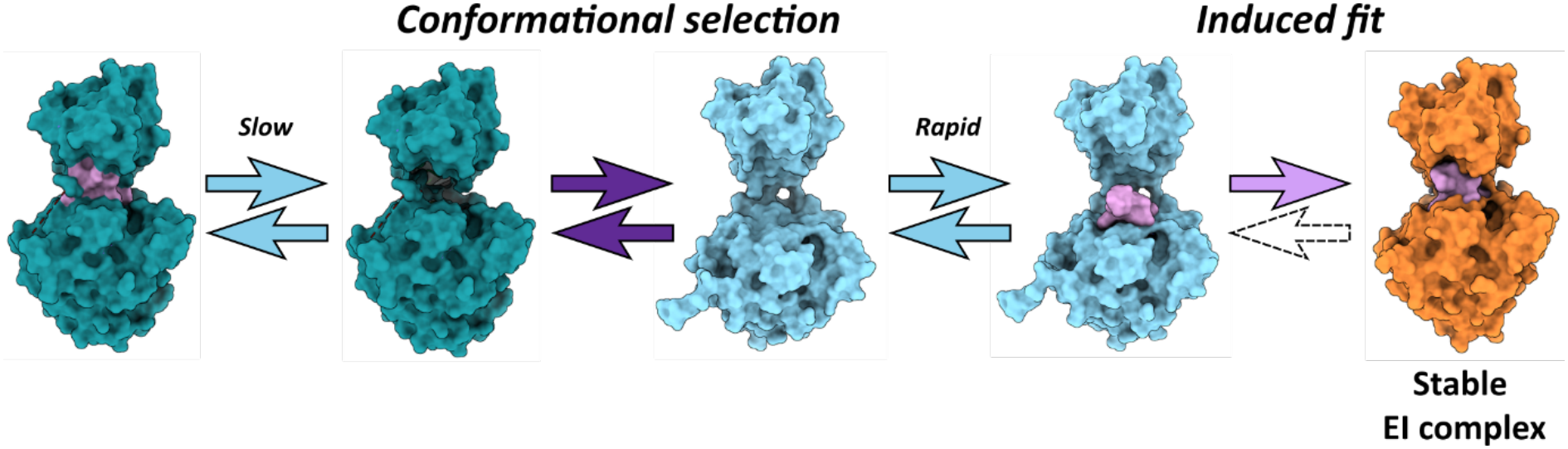
Cyclic-ISO-ERWGHPraFIK forms a stable complex with PaAP. Diagram summarizing a potential three-step binding mechanism for cyclic-ISO-ERWGHPraFIK and cyclic-ERWGHDFIK. Two forms of enzyme pre-exist in the equilibrium, and both forms can bind to the inhibitor but with different binding kinetics. A slow conformational change is followed by the binding to one form of PaAP with rapid kinetics, which is followed by a slow conformational change that ultimately traps the protein in a stable inhibited complex

## Conclusions

Here we exploited unique features of the aminopeptidase PaAP to develop a tight-binding inhibitor, ultimately trapping the enzyme in a complex with residence time of days, from which only partial activity recovery was observed. Proteases and peptidases frequently sample open and close conformations.^54–56^ Here we demonstrate that different inhibitors can lead to distinct binding kinetics in PaAP, and propose that a complex binding mechanism is taking place, involving conformational selection followed by induced fit.

While our best inhibitor displays prolonged residence time, its effective lifetime in a complex biological system is expected to be reduced by proteolytic degradation. Peptide therapeutics are susceptible to cleavage by extracellular proteases, and degradation rates can vary significantly between biological matrices, potentially leading to reduced activity in higher-complexity assays despite favourable target-binding kinetics.^57^ Our conditions for bacterial growth, in the absence of competing bacteria or host factors, led to high levels of LasB and peptide cleavage. Future work should determine stability in more complex matrices, as well as how improved cyclic peptide inhibitors affect peptide degradation by PaAP to ultimately impact bacterial biofilms.

## Experimental

### Materials

All chemicals used in this investigation were purchased from Fisher Scientific (UK) and Sigma-Aldrich without further purification. All peptides except Ac-ERWGeHWIK, Ac-ERWGdHWIK, and Ac-ERWGH-(β-homoPra)-FI(Orn) were purchased from GenScript (UK) with more than 95% purity, whereas the other three peptides were purchased from Peptide Protein Research Ltd. (UK) and obtained with more than 90% purity.

### Strains and media

*P. aeruginosa* PA14 and the PaAP deletion strain (ΔPaAP) were obtained from Dr. Megan Bergkessel (University of Dundee).^21^ SHuffle® T7 Competent *E. coli* was purchased from New England Biolabs (UK).

Lysogeny broth (LB) contains 10 g/L NaCl, 10 g/L tryptone, and 5 g/L yeast extract and was supplied with 0.1g/L ampicillin for PaAP expression. Where LB agar was required to select colonies transformed with the expression plasmid for PaAP, 15 g/L agar and 0.1g/L ampicillin were supplied. Jensen’s medium contains 85.6 mM NaCl, 14.4 mM K_2_HPO_4_, 92 mM L-glutamic acid, 24 mM L-valine, 8 mM L-phenylalanine, 70 mM glucose, 1.33 mM MgSO_4_, 0.14 mM CaCl_2_, 3.9 μM FeCl_3_, and 8.5 μM ZnCl_2_, and was filter-sterilized before use.

### Purification of PaAP

The C-terminal truncated PaAP was expressed and purified as previously described.^21^ Briefly, the expression plasmid encoding PaAP (PA14_26020) with a thrombin cleavage site inserted after K486 was constructed in the pJ414 vector that contains an N-terminal His_6_ tag and a TEV protease cleavage site. The plasmid was transformed into SHuffle® T7 Competent *E. coli* (NEB). A 10 mL overnight culture was diluted 1:100 into LB media supplied with 100 mg/L ampicillin. Cells were grown at 37℃ while shaking at 180 rpm until OD reached 0.8. IPTG was to a final concentration of 1mM to induce protein expression, taking place overnight at 18℃ while shaking at 180 rpm. Cells were collected by centrifugation at 6,900 g for 10 minutes at 4℃ and resuspended in lysis buffer (50 mM HEPES, 250 mM NaCl, 20 mM imidazole, pH 8.0) supplied with 10 μg/mL DNase I and 1 mg/mL lysozyme. Cells were passed through a continuous flow cell disruptor (CONSTANT SYSTEMS) at 25,000 psi at 7 ℃ for three times, and the lysate was centrifuged at 32,800 g for 30 minutes at 4℃ and filtered through 0.22 µm membrane filters. The cell lysate was loaded to a 5 mL HisPrep FF (Cytiva Life Sciences) using a peristaltic pump in a circular loop for 40 minutes on ice at the flow rate of 5 mL/min. The column was moved to an ÄKTA® start protein purification system (Cytiva Life Sciences), and PaAP was eluted followed by a linear gradient of imidazole (0-20 CV: 0% elution buffer (50 mM HEPES, 250 mM NaCl, 300 mM imidazole, pH 8.0); 20-40 CV: linear gradient until 100% elution buffer; 40-50 CV: 100% elution buffer; 50-55 CV: 0% elution buffer), where all eluate after the first 20 CV was fractionated into 10 mL and collected in 15 mL fractions. During gradient elution, the gradient was held once unbound proteins start to elute and continued after a complete elution peak was observed. Fractions were analysed by SDS-PAGE to access the molecular weight and purity, and those with the expected molecular weight for PaAP were pooled and dialysed against 2L dialysis buffer (25 mM Tris-HCl, 200 mM NaCl, pH 8.5) at 4℃ overnight with TEV protease (1 mg per 50 mg protein) and thrombin (5U per mg protein, Cytiva Life Sciences) to remove N-terminal His_6_ tag and the C-terminus of PaAP, respectively. A second Ni-NTA purification was carried out to remove TEV and the His_6_ tag, followed by purification by size-exclusive chromograph using a Superdex 200 pg 26/600 HiLoad column (Cytiva Life Sciences). Fractions containing PaAP were pooled, concentrated to 10 mg/mL, flash frozen in liquid nitrogen, and stored in −80℃.

### Steady-state kinetic characterization of PaAP

Initial characterization of PaAP revealed that the protein can catalyze the hydrolysis of leucine-p-nitroanilide (Leu-pNA) to p-nitroanilide, which can be monitored by change in absorbance at 405 nm without adding zinc ions to the reaction mixture, suggesting that the protein was purified in the active form with zinc bound. Addition of more zinc ions, however, inhibit PaAP activity with an IC_50_ of 12.5 ± 0.8 μM (Figure S1E) with 2mM Leu-pNA, and thus, the reaction buffer was not supplied with zinc (II).

To determine the steady-state kinetics for PaAP, a serial dilution of 100x Leu-pNA stock was prepared in DMSO. 100 nM PaAP was added to initiate the hydrolysis of the substrate in reaction buffer (25 mM Tris-HCl, 100 mM NaCl, pH 8.5). UV405 was monitored with a BMG POLARstar microplate reader (BMG Labtech) for 12 minutes at 25 ℃, and the linear part of the progress curve with less than 10% substrate depletion was used to calculate the initial reaction rate. A calibration curve of pNA was established in the same buffer (Figure S1D), and the initial reaction rates were plotted against the substrate concentration to calculate the Michaelis-Menten constant (K_m_) and the turnover number (*k*_cat_) using the Michaelis-Menten equation (**Error! Reference source not found.**).

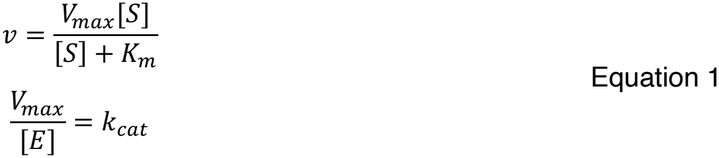

where *v* is the initial reaction rate, [S] is the substrate concentration, and [E] is the total enzyme concentration. All assays were performed in triplicate using independently prepared reaction mixtures from the same enzyme and substrate stocks. Replicates represent technical replicates.

### de novo design of PaAP inhibitors with BoltzGen

BoltzGen was installed on a high-performance computing cluster, Hypatia, at the University of St. Andrews according to the installation protocol. (https://github.com/HannesStark/boltzgen). The crystal structure of PaAP with a bound cyclic peptide (PDB: 8ACK) was used to prepare the receptor structure, in which water molecules, the ligand, and all metal ions were removed from the PDB structure. Cyclic peptides with 8-16 residues were designed. Epitopes at both domains were assigned, and residues chelating with zinc ions were assigned as non-interacting residues. 60,000 binders were generated using BoltzGen, and four binders were selected for testing from the top 100 binders after filtering through a validation pipeline, where the binding structure was validated by twenty-five structures from five peptide docking models individually, followed by interaction analysis by Protein-Ligand Interaction Profiler ^59^ and AutoDock CrankPep (ADCP)^60^

### Determining apparent *K*_i_ for PaAP inhibitors with an activity assay of Leu-pNA hydrolysis

A serial dilution of inhibitors was prepared in 10x with milliQ water. The reaction was initiated by adding 100 nM PaAP to the mixture of 2 mM Leu-pNA and PaAP inhibitors in reaction buffer. Absorption at 405 nm was monitored with a BMG POLARstar microplate reader (BMG Labtech) for 12 minutes at 25 ℃. All assays were performed in triplicate using independently prepared reaction mixtures from the same enzyme and substrate stocks.

Replicates represent technical replicates. The initial rate was calculated, and the ratio of initial reaction rate in the presence (*v*_i_) and absence (*v*_0_) of PaAP inhibitors was plotted against the inhibitor concentration, and the plot was fitted with a modified Morrison’s equation (Equation 2). A factor (β) was added to account for the fractional enzyme activity at the saturating inhibitor concentrations.^61^

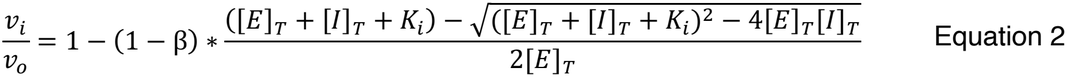

where [E]_T_ is the total enzyme concentration, *K*_i_ is the dissociation constant of the inhibitor, [I]_T_ is the total inhibitor concentration.

### in-silico alanine scanning

To prepare the protein structure for *in silico* alanine scanning, the C-terminal peptide (ERWGHDFIK) was extracted from the crystal structure of the full-length PaAP (PDB ID: 8ACR) and assigned as chain B.

After removing all water molecules, the structure was submitted to BUDE Alanine Scan ^37,40^ (https://pragmaticproteindesign.bio.ed.ac.uk/balas/), MutaBind2 ^35^ (https://lilab.jysw.suda.edu.cn/research/mutabind2/), mCSM-PPI2 webserver ^39^ (https://biosig.lab.uq.edu.au/mcsm_ppi2/), DDMut-PPI ^62^ (https://biosig.lab.uq.edu.au/ddmut_ppi/), and BeTaMuSiC ^63^ (http://babylone.3bio.ulb.ac.be/beatmusic/) for alanine scanning. The predicted ΔΔG was converted to the change of mutant to the wild-type, and units were converted to kcal/mol.

### Docking Ac-ERWGHDFIK to the open form of PaAP

A template-derived molecular docking was performed with PyRosetta. ^64^ Chain A of the crystal structure of cyclic-ISO-ERWGHDFIK-bound PaAP (PDB: 8ACK) was used to prepare for the docking as a receptor. All water molecules, sodium ions, and crystallography additives were removed, and all five zinc ions and disulfide bonds were preserved. The linear Ac-ERWGHDFIK was prepared by extracting, linearizing the cyclic-ISO-ERWGHDFIK in the crystal structure, and adding an acyl group to its N-terminus with PyRosetta. 64 peptide conformers were generated, and half of which were randomly sampled from allowed Ramachandran regions, and the other half of which were generated by applying φ/ψ perturbations to the built conformation. After defining the binding pocket, 512 orientations were generated for each conformer, followed by ranking the placement according to the suitable distance of contacted atoms with PaAP.

For each conformer, top two placements were used as the starting pose for all-atom docking. Peptide backbone, sidechain, and position were optimized alongside receptor side chains within 10 Å of each starting pose. Geometrically acceptable poses were ranked by the interface score of the bound protein-peptide complex minus that of separated protein and peptide and were clustered by C_α_ RSMD of the peptide in the receptor frame. The highest-ranked pose underwent restrained explicit-solvent minimization in OpenMM8.6 using Amber ff19SB force field in a water box of 10 Å in each direction. Potassium ions were used to balance the negative charges. The movement of protein backbone and zinc binding sites were restrained, and the side chains had more freedom to relax.

### Determining the stability and half-life of inhibitors in bacterial culture supernatant

The peptide was added to cell-free overnight culture supernatant in LB medium, and the reaction was incubated at 37℃. 30 μL was collected at desired time points, and the reaction was quenched by adding an equal volume of 1% TFA, followed by diluting the sample with 60 μL 0.1% formic acid and centrifuging at 17,000 g for 15 minutes at room temperature. 1 μL of 1 mM caffeine was added to 99 μL of samples as an internal standard.

LC-MS analysis was carried out in a Waters ACQUITY Arc system coupled with a Waters ACQUITY QDa detector. 10 μL of sample were injected into XSelectTM PREMIER HSST3 column (2.5 μm 4.6 x 50 mm) maintained at 40℃. To elute peptides, 0.1% formic acid in water (mobile phase A) and 0.1% formic acid in acetonitrile (mobile phase B) were used with a gradient (0-2 min: 1% B, 2-9 min: 1%-99% B in a linear gradient, 9-11 min: 99% B, 11-14min: 1% B) at a flow rate of 0.4 mL/min. Ions of interest with selected *m/z* ratios were detected with an ACQUITY QDa mass detector (Waters). *m/z* ratios for detecting peptides were listed in Table S2.

The elution peak from the chromatogram in each selected ions recording (SIR) channel was identified by comparing the change of intensity over several incubation time as well as with the negative control. The elution peak was integrated, and the peak area was normalized to the peak area of caffeine to correct for variations in injection volume. All experiments were performed with two biological replicates, each of which was analysed twice by LC-MS independently. The peak area of the full-length peptide was integrated, and the half-life was estimated by fitting the data into a single exponential equation (**Error! Reference source not found.**), where Y is the normalized peak are, A is the amplitude, b is the offset, and c is the observed rate constant.

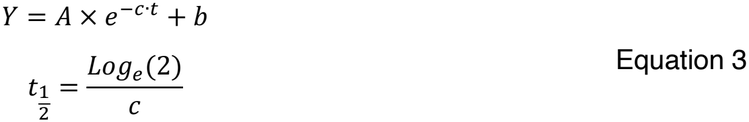

For cyclic-ISO-ERWGHPraFIK, 10x inhibitor stock prepared in water was added to the 50 μL of cell-free culture supernatant of an overnight culture of the WT strain in LB to the final concentration of 100 μM in a 96-well plate. 50 μL of 4 mM Leu-pNA were added to determine PaAP activity after 0.5h, 6h, and 22h incubation using a BMG POLARstar microplate reader (BMG Labtech). Cell-free supernatant from the ΔPaAP strain was utilized as the negative control. All experiments were repeated with three biological replicates with two technical replicates.

### Characterizing the binding kinetics of PaAP inhibitors

A stopped-flow spectrophotometer SX20 (Applied Photophysics) was utilized to investigate the interaction between inhibitors and PaAP at 25℃. Briefly, a serial dilution of each inhibitor was prepared in reaction buffer to 2x concentration (1.25, 2.5, 5, 10, and 20 μM). A 2x PaAP stock was prepared and buffer-exchanged to the reaction buffer by a PD-10 desalting column (Cytiva Life Sciences) and diluted to 2 μM after filtering through a 0.22 μm filter.

To measure changes in tryptophan fluorescence, the excitation wavelength was set to 290 nm, and a 320 nm cut-off emission filter was used. Slits for excitation and emission were 1 nm and 2 nm, respectively. For each ligand concentration, 2 mL of 2 μM protein solution and 2 mL ligand solution were warmed up to approximately 25℃ for 3 minutes. Before acquiring data in triplicate, both samples were injected four times to equilibrate the chamber. Where a longer experiment time was required, 4000 data points were collected for the first 2 seconds and the next 3 minutes, respectively. Data for all peptide concentrations were acquired following the method above and were imported into KinTek Explorer V11.1.1 for data analysis.

For the binding kinetics shown in Table 3, a single-step binding model was used for global fit (Figure 5A), where *k*_on_ is the association rate constant and *k*_off_ is the dissociation rate constant.

After estimating the sigma factor using the aFit function to a single exponential equation in KinTek Explorer, data were fitted numerically, and Fitspace was generated to acquire the best fitted values for association rate constant and dissociation rate constant, *k*_on_ and *k*_off_, as well as boundaries for each rate constant.

Microscopic rate constants for the conformational selection mechanism were estimated using KinTek Explorer v11.1.1. Raw data with inhibitor concentration series of four concentrations were corrected for the intrinsic tryptophan fluorescence from the inhibitor and imported. The observable was indicated in Equation 4.

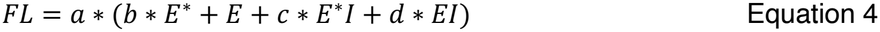

where a, b, c, d are scaling factors, E is the high-affinity form of PaAP, E* is the low-affinity form of PaAP, and E*I and EI are the enzyme-inhibitor complex formed with high-affinity form and low-affinity form, respectively.

### Recovery of activity of inhibitor-treated PaAP

10 μM of cyclic-ISO-ERWGHPraFIK or cyclic-ISO-ERWHGDFIK was added to 10 μM of PaAP, and the mixture was incubated at the room temperature. For each sampling, enzyme concentration was determined by Pierce™ Bradford plus protein assay using BSA as standard (0, 0.1, 0.2, 0.4, 0.6, 0.8, and 1 mg/mL). The activity was determined using the Leu-pNA assay after a 100-fold dilution into the reaction buffer ^21^, and normalized against the protein concentration to obtain *v*/E_T_.

To determine the activity recovery of PaAP, 200 μL of the mixture of 10 μM protein and 10 μM of cyclic-ISO-ERWGHPraFIK or cyclic-ISO-ERWGHDFIK was dialyzed in 250 mL of reaction buffer at 4℃, and samples were collected at desired time points to determine PaAP activity with Leu-pNA as mentioned above. PaAP dialysed in the same manner in the absence of inhibitors was used as a negative control. The recovery is defined as the difference of inhibition before and after dialysis.

### Global curve fitting with KinTek and model evaluation

Fluorescence data from stopped-flow spectrofluorometer were globally fitted using KinTek Explorer Version 11.1.1. Seven candidate kinetic mechanisms were evaluated, including one-step binding, induced fit, conformational selection, and extended mechanisms incorporating additional kinetic transitions.

Two experiments were set up for all models in the software. Experiment 1 contained data of the first two second after correcting for the background fluorescence of the ligand, and experiment 2 contained all data without any background correction. For mechanisms involving conformational selection, a simulated premixing step (t1) was introduced before the simulated mixing step (t2, Scheme 2). The premixing step contains 10 minutes to simulate the equilibrium of two populations of enzyme to avoid assigning arbitrary initial conditions to the populations. For one-step binding and induced-fit models, only a single mixing step was involved.

**Scheme 1.**
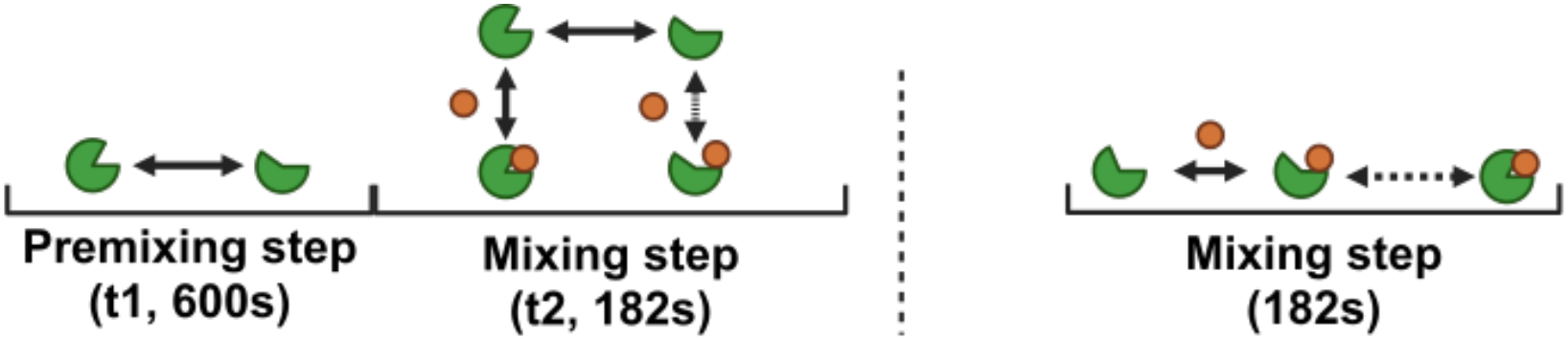
Schematic representation of the experimental setup for global fitting in KinTek Explorer. For mechanisms involving conformational selection (left), a simulated premixing step (t1) was introduced to establish the equilibrium distribution of free enzyme conformations before mixing the inhibitor and the enzyme in stopped-flow apparatus (t2). For one-step binding and induce-fit models, a single mixing step was used because no pre-equilibrium was required.

Fluorescence observables were defined as weighted sum of the concentrations of the relevant fluorescence species in the system, including E, E*, EI, EI*, and EI_2_, where applicable. Species-specific fluorescence coefficients were fitted to account for the differences in fluorescence intensity of these species.

Global fitting was performed for cyclic-ISO-ERWGHDIK and cyclic-ISO-ERWGHPraFIK using the configuration described above. Standard deviation (σ) was estimated by fitting the data to double-exponential analytical function to each experiment trace with the aFit function in KinTek and were used across all kinetic mechanism candidates. In addition, the time-dependent populations of species in the model were simulated in KinTek using the fitted values and compared qualitatively with the concentration-dependent inhibition observed in the steady-state activity assays to assess the consistency of the fitted kinetic mechanisms with the experimental inhibitory behaviours.

#### Supporting information

The Supporting information with protein sequences and raw data for gels, mass spec, cell viability is available free of charge. All raw data shown in the main paper images is available at DOI: 10.6084/m9.figshare.31821499.

## Acknowledgements

Q.G. was funded by Tenovus Research Scotland (Grant: T22-48), C.M.C. was funded by the BBSRC Pathfinder IAA BB/X511183/1 to the University of St Andrews) and by BB/Y005333/1. We thank the mass spectrometry facility in St Andrews, especially Sally Shirran and Silvia Synowski for support on peptide fingerprinting experiments. We thank Carlin Hamill for support on BindCraft and BoltzGen2. We are thankful to Rafael Guimaraes da Silva for discussions on conformational selection and to the “Enzymology Journal Club” group for insightful discussions on the manuscript.

## Author information

### Authors and Affiliations

#### University of St Andrews, School of Biology, North Haugh, Biomolecular Sciences Building, St Andrews, UK

Qingtian Gong & Clarissa Melo Czekster

### Contributions

Manuscript was written by Q.G., but all authors contributed to the final form. All authors have given approval to the final version of the manuscript. Specific contributions are as follows:

Q.G. conducted all experiential work, and C.M.C. supervised Q.G., C.M.C. and Q.G. participated in project conception, analyzed and interpreted data, revised manuscript.

### Corresponding author

Correspondence to Clarissa Melo Czekster.

## Notes

### Competing Interest Statement

The authors have declared no competing interest.

