## Supplementary information for "Engineering long residence time in a cyclic peptide inhibitor of *Pseudomonas aeruginosa* aminopeptidase PaAP"

*To whom correspondence should be addressed: Clarissa Melo Czekster - School of Biology, University of St Andrews, Biomedical Sciences Research Complex, St Andrews, Fife KY16 9ST, U.K. Email: cmc27@standrews.ac.uk

### Table of contents



**Supplementary Tables ... 1**

- Table S1. Amino acid sequence of PaAP before and after TEV protease and thrombin treatment. ... 1
- Table S2. Mass-to-charge values (*m/z*) and retention times of peptide fragments monitored by LC-MS. ... 2
- Table S3. Fitted parameters for data shown in Figure 2A. ... 4
- Table S4. Inhibitors parameters of peptides designed to improve stability. ... 5
- Table S5. Inhibition of two cyclic peptide inhibitors added freshly after the overnight dialysis experiment shown in Figure 6D&E. ... 6
- Table S6. Summary of global fitting results for stopped-flow fluorescence data obtained with cyclic-ISO-ERWGHDFIK and cyclic-ISO-ERWGHPraFIK using KinTek Explorer (version 11.1.1). ... 7

**Supplementary Figures ... 8**

- Figure S1. Characterization of the C-terminal truncated PaAP and the inhibition of PaAP by the C-terminal peptide. ... 8
- Figure S2. Effects of four BoltzGen-designed cyclic peptide binders on wild-type PaAP and the R194A mutant. ... 9
- Figure S3. Effects of the C-terminal on wild-type PaAP and PaAP R194A mutant. ... 10
- Figure S4. Inhibition curves of alanine-substituted mutants of the parent peptide Ac-ERWGHDFIK. ... 11
- Figure S5. LC–MS analysis of click-reaction products. ... 12
- Figure S6. Detection of cleaved products from four linear peptide inhibitors by LC-MS. ... 13
- Figure S7. Relative quantification of peptide fragments of Ac-ERWGHPraFIK in the culture of matured biofilms. ... 14
- Figure S8. Inhibition curves of (A) cyclic-ISO-ERWGHPraFIK and (B) cyclic-ISO-ERWGHDFIK to PaAP. ... 15
- Figure S9. FitSpace error analysis of association and dissociation rate constants for four linear peptide inhibitors binding to PaAP. ... 16
- Figure S10. Lineweaver-Burk plots of PaAP activity after preincubation with cyclic-peptide inhibitors. ... 17
- Figure S11. Intact-protein mass spectra of PaAP following the preincubation of cyclic-ISO-ERWGHPraFIK. ... 18
- Figure S12. Stopped-flow fluorescence measurements of the interaction between the cyclic peptide inhibitor and the wild-type PaAP as well as PaAP R194A mutant. ... 19
- Figure S13. Preincubation with cyclic-ISO-ERWGHPraFIK reduced the activity of PaAP. ... 20
- Figure S14. FitSpace analysis and fitted values of microscopic kinetic parameters for six inhibition models. ... 24

**Reference ........................................ 26**

### Supplementary Tables

**Table S1. Amino acid sequence of PaAP before and after TEV protease and thrombin treatment.**The N-terminal $His_6$ tag and C-terminal peptide were removed using TEV protease and thrombin, respectively.

***PaAP prior to TEV protease and Thrombin treatment*:**

HHHHHHDYDIPTTENLYFQGSEAQQFTEFWTPGKPNPSICKSPLLVSTPLGLPRCLQASNVVKRLQKLEDIASLN
DGNRAAATPGYQASVDYVKQTLQKAGYKVSVQPFPFTAYYPKGPGSLSATVPQPVTYEWEKDFTYLSQTEAGDVT
AKVVPVDLSLGAGNTSTSGCEAEDFANFPAGSIALIQRGTCNFEQKAENAAAAGAAGVIIFNQGNTDDRKGLENV
TVGESYEGGIPVIFATYDNGVAWSQTPDLQLHLVVDVVRKKTETYNVVAETRRGNPNNVVMVGAHLDSVFEGPG
INDNGSGSAAQLEMAVLLAKALPVNKVRFAWWGAEEAGLVGSTHYVQNLAPEEKKKIKAYLNFDMIGSPNFGNF
IYDGDGSDFGLQGPPGSAAIERLFEAYFRLRGQQSEGTEIDFRSDYAEFFNSGIAFGGLFTGAEGLKTEEQAQKY
GGTAGKAYDECYHSKCDGIANINQDALEIHSDAMAFVTSWLSLSTKVVDDEIAAAGQKLVPRGSQMQKSASQIE
RWGHDFIK

***PaAP after protease treatment and purification***

TPGKPNPSICKSPLLVSTPLGLPRCLQASNVVKRLQKLEDIASLNDGNRAAATPGYQASVDYVKQTLQKAGYKVS
VQPFPFTAYYPKGPGSLSATVPQPVTYEWEKDFTYLSQTEAGDVTAKVVPVDLSLGAGNTSTSGCEAEDFANFPA
GSIALIQRGTCNFEQKAENAAAAGAAGVIIFNQGNTDDRKGLENVTVGESYEGGIPVIFATYDNGVAWSQTPDLQ
LHLVVDVVRKKTETYNVVAETRRGNPNNVVMVGAHLDSVFEGPGINDNGSGSAAQLEMAVLLAKALPVNKVRF
AWWGAEEAGLVGSTHYVQNLAPEEKKKIKAYLNFDMIGSPNFGNFIYDGDGSDFGLQGPPGSAAIERLFEAYFR
LRGQQSEGTEIDFRSDYAEFFNSGIAFGGLFTGAEGLKTEEQAQKYGGTAGKAYDECYHSKCDGIANINQDALEI
HSDAMAFVTSWLSLSTKVVDDEIAAAGQKLVPR

**Table S2. Mass-to-charge ratios (*m/z*) and retention times of peptide fragments monitored by LC-MS.**

Peptide fragments were monitored using selected-ion recording (SIR). Retention time was assigned based on the corresponding elution peak. Where no elution peaks of the corresponding SIR were detected, no retention time was reported and marked as a dash. The charged state of each selected ion was indicated in the parenthesis.

| Peptide | Selected Ion Recording (SIR) | m/z ratio | Retention time (min) |
| --- | --- | --- | --- |
| Ac-ERWGHDFIK | Ac-ERWGHDFIK | 615.30 (+2) | 6.68 |
| | Ac-ERWGHDFI | 551.26 (+2) | - |
| | Ac-ERWGHDF | 494.72 (+2) | 6.75 |
| | Ac-ERWGHD | 421.18 (+2) | 6.32 |
| | Ac-ERWGH | 726.33 (+1) | - |
| | Ac-ERWG | 589.27 (+1) | 6.65 |
| | RWGHDFIK | 529.78 (+2) | - |
| | WGHDFIK | 451.72 (+2) | - |
| | GHDFIK | 716.37 (+1) | - |
| | HDFIK | 659.35 (+1)<br>330.38 (+2) | 6.26 |
| | DFIK | 522.29 (+1) | - |
| | FIK | 407.27 (+1) | 6.13 |
| Ac-ERWGHAFIK | Ac-ERWGHAFIK | 593.31 (+2) | 6.68 |
| | Ac-ERWGHAFI | 529.26 (+2) | - |
| | Ac-ERWGHAF | 472.72 (+2) | - |
| | Ac-ERWGHA | 399.19 (+2) | 6.35 |
| | Ac-ERWGH | 363.67 (+2) | 6.30 |
| | Ac-ERWG | 589.27 (+1) | 6.63 |
| | Ac-ERW | 532.25 (+1) | - |
| | Ac-ER | 346.17 (+1) | - |
| | RWGHAFIK | 507.78 (+2) | - |
| | WGHAFIK | 429.73 (+2) | - |
| | GHAFIK | 672.38 (+1) | - |
| | HAFIK | 615.36 (+1) | - |
| | AFIK | 478.3 (+1) | - |
| | FIK | 407.27 (+1) | 6.13 |

| | | | |
| --- | --- | --- | --- |
| Ac-ERWGHPraFIK | Ac-ERWGHPraFIK | 605.31 (+2) | 6.77 |
| | Ac-ERWGHPraFI | 541.26 (+2) | - |
| | Ac-ERWGHPraF | 484.72 (+2) | 6.85 |
| | Ac-ERWGHPra | 821.37 (+1) | 6.45 |
| | Ac-ERWGH | 726.33 (+1) | 6.30 |
| | Ac-ERWG | 589.27 (+1) | 6.65 |
| | Ac-ERW | 532.25 (+1) | - |
| | RWGHPraFIK | 519.78 (+2) | - |
| | WGHPraFIK | 441.73 (+2) | - |
| | GHPraFIK | 348.69 (+2) | 6.46 |
| | HPraFIK | 320.18 (+2) | - |
| | PraFIK | 502.30 (+1) | - |
| | FIK | 407.27 (+1) | 6.14 |
| Internal standard | Caffeine | 195.19 (+1) | 6.73 |

**Table S3. Fitted parameters for data shown in Figure 2A.** The fitted amplitude (Amp), apparent rate constant (c), and offset (b) are reported with the standard errors from two technical replicates.

| Peptide | Amplitude (Amp) | Rate constant (c) ($h^{-1}$) | Offset (b) |
| --- | --- | --- | --- |
| Ac-ERWGHDFIK | 7.36 ± 0.19 | 0.64 ± 0.04 | 0.24 ± 0.16 |
| Ac-ERWGHAFIK | 4.63 ± 0.02 | 13.65 ± 8.42 | 0.02 ± 0.01 |
| Ac-(Pra)-ERWGHDFIK | 8.44 ± 0.45 | 0.75± 0.10 | 0.18 ± 0.34 |
| Ac-ERWGHPraFIK | 6.61 ± 0.02 | 11.5 ± 1.83 | 0.37 ± 0.01 |

**Table S4. Inhibitors parameters of peptides designed to improve stability.** Substituted residues are highlighted in purple. Values are reported with standard errors from three technical replicates. ΔΔG was calculated as the difference between the inhibitory free energy of the modified and parent peptides ($\Delta G_{mutant}$ – $\Delta G_{parent}$). N-methyl-His denotes 1-methylhistidine, and β-homoPra denotes L-β-homopropargylglycine. D-amino acids are indicated by lowercase one-letter codes.

| **Peptide** | **$K_i$**[a] **(μM)** | β[b] | **ΔΔG (kJ/mol)** |
| --- | --- | --- | --- |
| Ac-ERWG**dHW**IK | 0.64 ± 0.08 | 0.44 ± 0.01 | 4.15 ± 0.52 |
| Ac-ERWG**eHW**IK | 3.10 ± 0.45 | 0.69 ± 0.01 | 8.06 ± 1.17 |
| Ac-ERWG-(**N-methyl-His**)-(**Pra**)-**W**IK | 0.06 ± 0.01 | 0.32 ± 0.01 | -1.72 ± 0.11 |
| Ac-ERWGH-(**β-hPra**)-FI-(**Orn**) | 0.11 ± 0.03 | 0.42 ± 0.01 | -0.22 ± 0.06 |

[a] Apparent $K_i$ and β values were acquired by fitting the inhibitory curve to a quadratic equation (**Error! Reference source not found.**).

[b] β is a fractional enzyme activity to describe the partial inhibition at the saturating concentration of inhibitors.

**Table S5. PaAP retains the ability to be inhibited by cyclic peptides after overnight dialysis. Data displayed in Figure 6D&E.**

Two cyclic peptide inhibitors were added to PaAP after overnight dialysis, and the inhibition of these freshly added cyclic peptide inhibitors was evaluated as the ratio of PaAP activity between sample ③ and sample ④ (Treated PaAP which was pre-incubated with cyclic peptide prior to dialysis) as well as sample ① and sample ② (Untreated PaAP, not pre-incubated with inhibitor before dialysis).

| Inhibitor | Treated PaAP | Untreated PaAP |
| --- | --- | --- |
| cyclic-ISO-ERWGHPraFIK | 17 ± 4% | 13 ± 2% |
| cyclic-ISO-ERWGHDFIK | 18 ± 3% | 16 ± 2% |

**Table S6. Summary of global fitting results for stopped-flow fluorescence data obtained with cyclic-ISO-ERWGHDFIK and cyclic-ISO-ERWGHPraFIK using KinTek Explorer (version 11.1.1).**

The goodness of fit for each kinetics model was evaluated using $Chi^2$ and reduced $Chi^2$ ($Chi^2$/DoF). The number of fitted parameters (NoP) and the simulated concentrations of total free enzymes are also reported. The kinetic models, best fitted values, and FitSpace error analysis are presented in Figure S14.

| Model [a] | $Chi^2$ | Reduced $Chi^2$ [b] | NoP [c] | Concentration of total free enzymes (µM) [d] |
| --- | --- | --- | --- | --- |
| OS | 86348 | 2.16 | 2 | 11.3 |
| IF | 57351 | 1.43 | 4 | 4.8 |
| CS | 45487 | 1.14 | 4 | 4.6 |
| CS + NB | 41193 | 1.05 | 6 | 4.0 |
| CS + IF | 44347 | 1.11 | 6 | 5.4 |
| CS + H/LB | 44539 | 1.11 | 6 | 0.7 |
| CS + H/LB + IF | 40120 | 1.00 | 8 | 0.2 |
| OS | 177537 | 5.54 | 2 | 5.0 |
| IF | 113254 | 3.54 | 4 | 5.8 |
| CS | 69119 | 2.16 | 4 | 11.2 |
| CS + NB | 28525 | 0.89 | 6 | 4.0 |
| CS + IF | 35626 | 1.11 | 6 | 3.3 |
| CS + H/LB | 31492 | 0.98 | 6 | 4.0 |
| CS + H/LB + IF | 29057 | 0.90 | 8 | 1.4 |

[a] Model abbreviations: OS: one-step binding; IF: induced fit; CS: conformational selection; CS + NB: conformational selection with nonspecific binding; CS + IF: conformational selection with induced fit; CS + H/LB: conformational selection with high- and low- affinity binding sites; CS + H/LB+IF: conformational selection with high- and low- affinity binding sites and an induced fit after the high affinity binding.

[b] Degrees of freedom (DoF) were calculated as the number of data points minus the number of fitted parameters. Reduced $Chi^2$ was calculated as $Chi^2$/DoF quantitively evaluate the goodness of fitting and should approach one for a good fit. [1]

[c] NoP denotes the number of fitted parameters.

[d] Total free enzyme concentrations were estimated from the simulation using the best fitted microscopic kinetic parameters. Simulation was performed for 10 minutes and 5 minutes for cyclic-ISO-ERWGHDFIK and cyclic-ISO-ERWGHPraFIK, respectively. The starting concentration of enzyme was 20 µM for models involving conformational selection and 10 µM for other models.

### Supplementary Figures

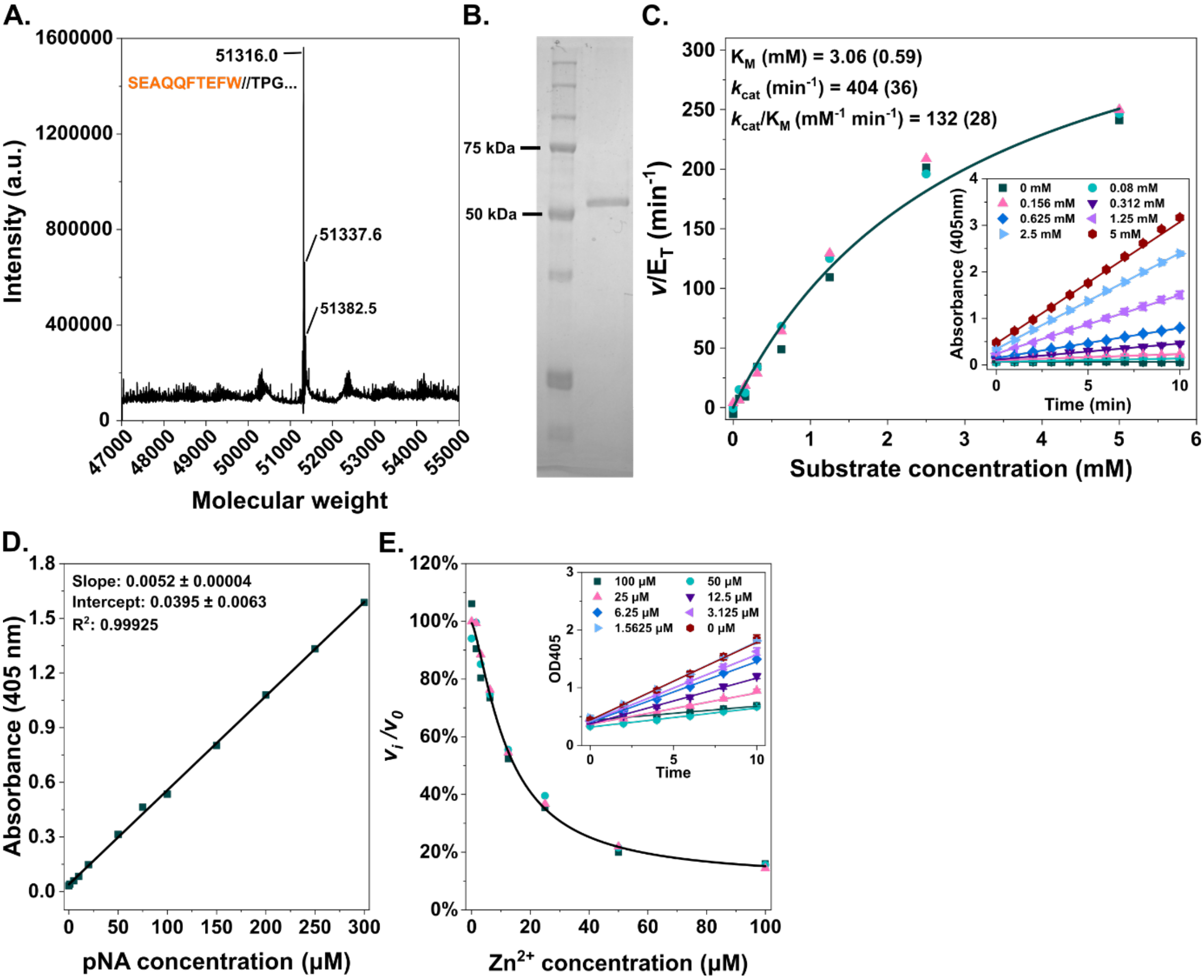


**Fig. S1** Characterization of the C-terminal truncated PaAP and the inhibition of PaAP by the C-terminal peptide.

(A) Mass spectrum of purified PaAP without its C-terminus. The observed molecular mass is consistent with the loss of the N-terminal sequence highlighted in orange, potentially through an auto-processing of its N-terminus. (B) SDS-PAGE of purified PaAP. (C) Steady-state kinetics of PaAP determined with Leu-pNA as the substrate. The insets show the corresponding reaction progress curves used to determine initial reaction rates, and error bars represent the standard error of three technical replicates. Standard errors for $K_m$ and $k_{cat}$ are shown in parenthesis. (D) Calibration curve of p-nitroaniline (pNA) in the reaction buffer; (E) Effect of $Zn^{2+}$ concentration on PaAP activity. PaAP_T exhibited catalytic activity without additional $Zn^{2+}$, whereas increasing $Zn^{2+}$ concentrations inhibited its activity. The inset shows the corresponding reaction progress curves.

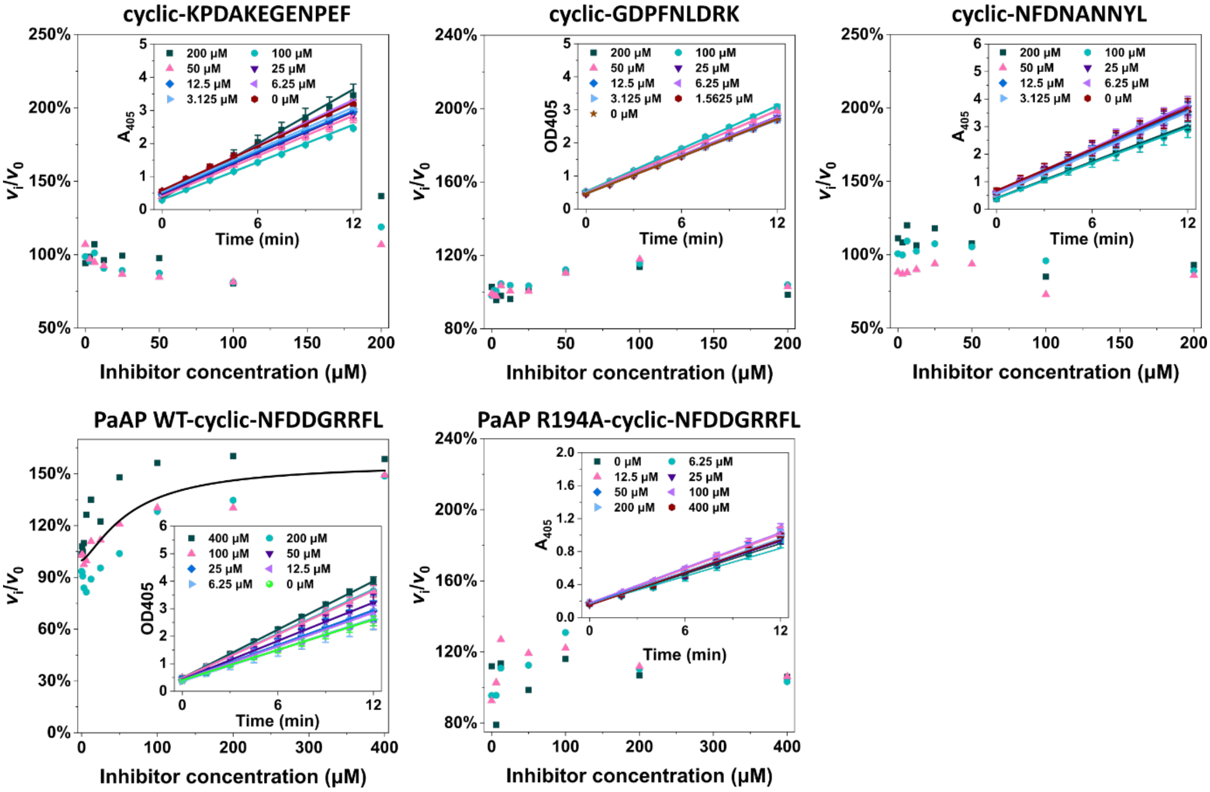


**Fig. S2** Effects of four BoltzGen-designed cyclic peptide binders on wild-type PaAP and the R194A mutant.

Effects of four *in silico* designed cyclic peptide binders on wild-type PaAP. Cyclic-NFDDGRRFL was also tested against the PaAP R194A mutant. The concentration-dependent activation of wild-type PaAP by cyclic-NFDDGRRFL was fitted into a Hill equation to determine the half-maximum effective concentration ($EC_{50}$). The insets show the corresponding reaction progress curves used to determine initial reaction rates, and error bars represent the standard error of three technical replicates.

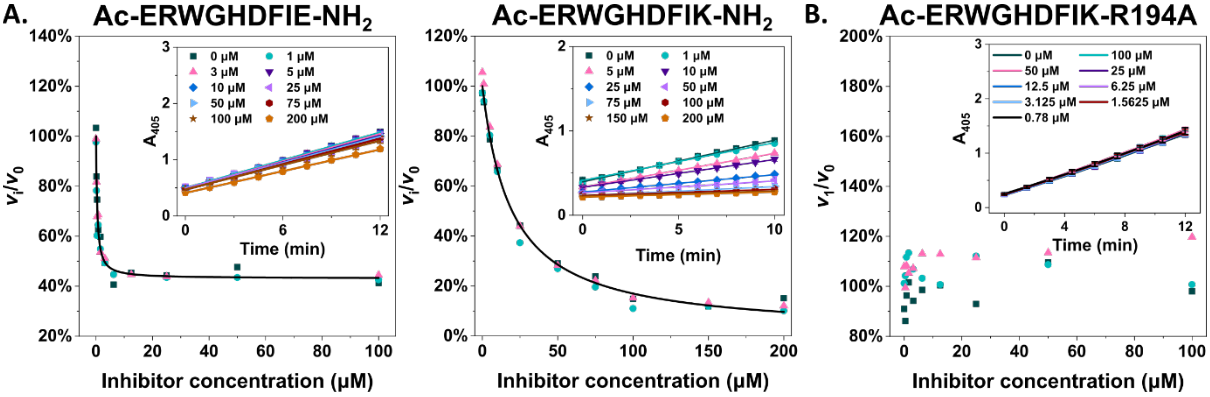



**Fig. S3** Effects of the C-terminal on wild-type PaAP and PaAP R194A mutant.

(A)Inhibition curves of Ac-ERWGHDFIE-NH2 and Ac-ERWGHDFIK-NH2 against wild-type PaAP. (B) Effect of Ac-ERWGHDFIK on the activity of PaAP R194A mutant. Inhibition curves in panels A and B were fitted to a quadratic equation (black curve - Equation 2). The insets show the corresponding reaction progress curves used to determine initial reaction rates, and error bars represent the standard error of three technical replicates.

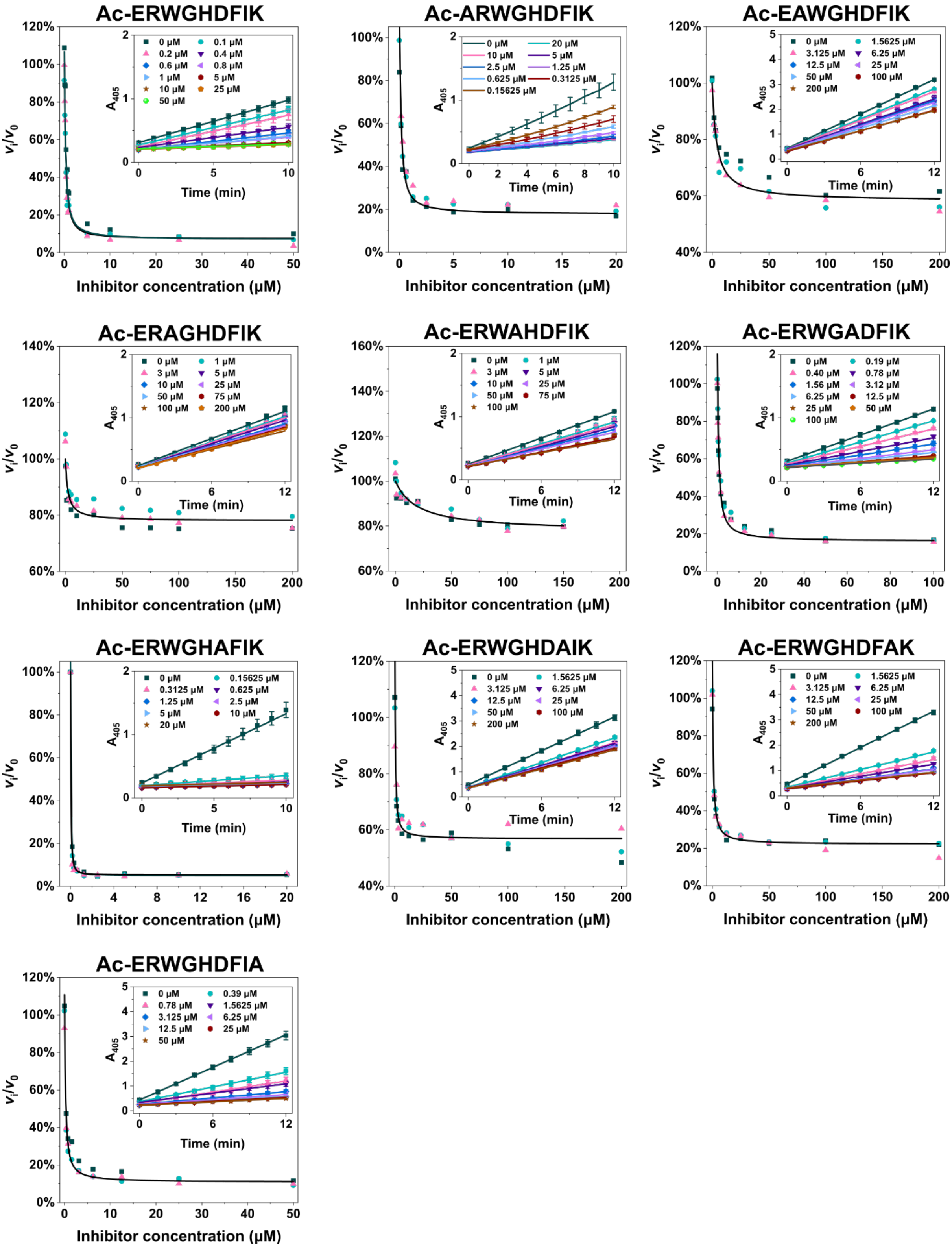



**Fig. S4** Inhibition curves of alanine-substituted mutants of the parent peptide Ac-ERWGHDFIK.

Inhibition curves of all peptide inhibitors in Table 1 against wild-type PaAP. All inhibition curves were fitted with a quadratic equation (Equation 2 – fitted curve in black). The insets show the corresponding reaction progress curves used to determine initial reaction rates, and error bars represent the standard error of three technical replicates.

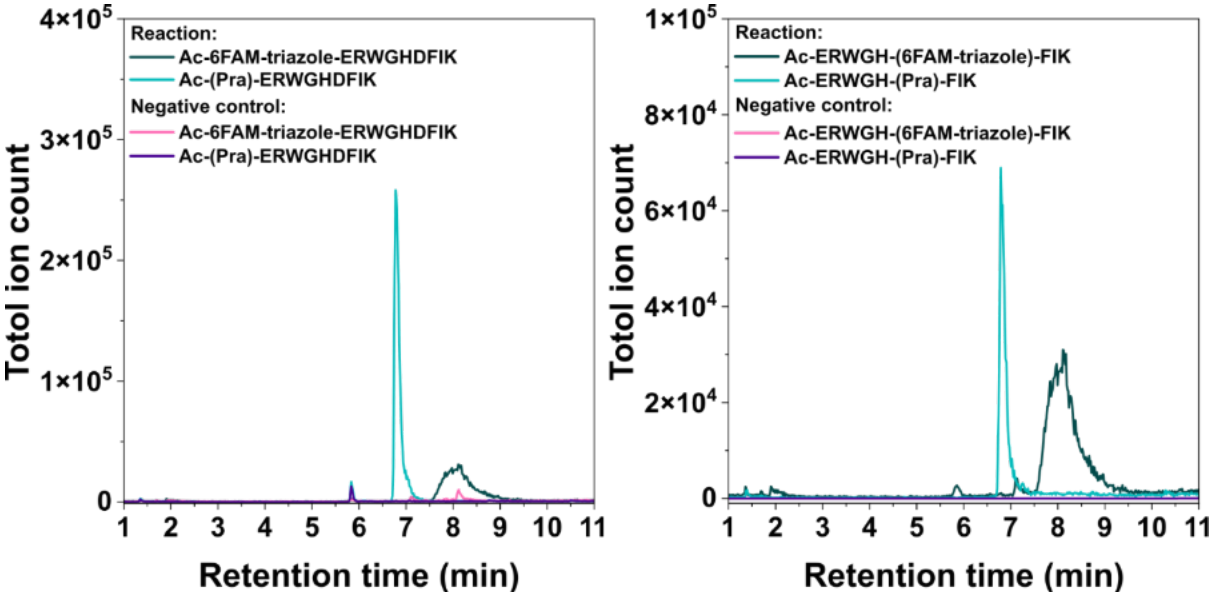


**Fig. S5** LC–MS analysis of click-reaction products.
The azide-functionalised fluorophore 6-FAM-azide was reacted with Ac-PraERWGHDFIK (left) and Ac-ERWGHPraFIK (right) via azide-alkyne cycloaddition. Reaction products were detected by LC-MS. Chromatograms of the corresponding SIR channels in reactions and negative controls without peptides are shown for comparison.

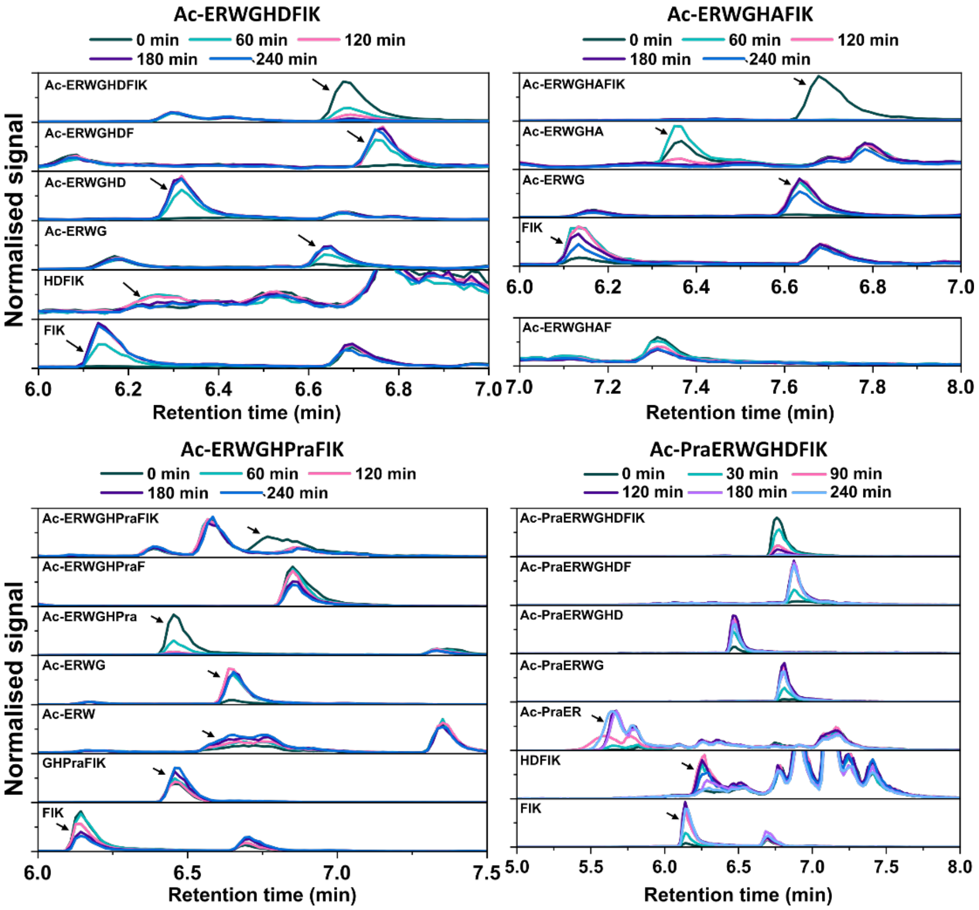


**Fig. S6** Detection of cleaved products from four linear peptide inhibitors by LC-MS. Single ion recording (SIR) chromograms of fragment peptides generated by cleavage of Ac-ERWGHDFIK, Ac-ERWGHAFIK, Ac-ERWGHPraFIK, and Ac-PraERWGHDFIK. All possible fragment ions after one cleavage were searched by LC-MS. Where multiple peaks in a chromogram were observed, the unique peak is indicated by an arrow. The *m/z* values used to monitor individual peptide fragments are listed in Table S2. Representative chromograms from two biological replicates are shown.

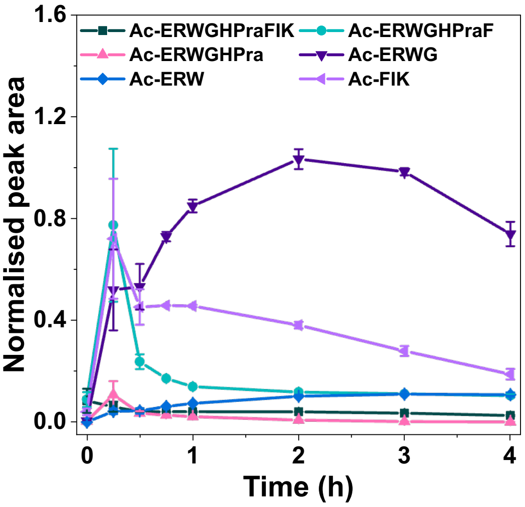


**Fig. S7** Relative quantification of peptide fragments of Ac-ERWGHPraFIK in the culture of matured biofilms.

The normalised LC–MS peak areas of Ac-ERWGHPraFIK and its detected peptide fragments were monitored over 4 h of incubation with mature biofilm cultures. All peak areas were normalised against the peak area of caffeine. All experiments were conducted from two biological replicates.

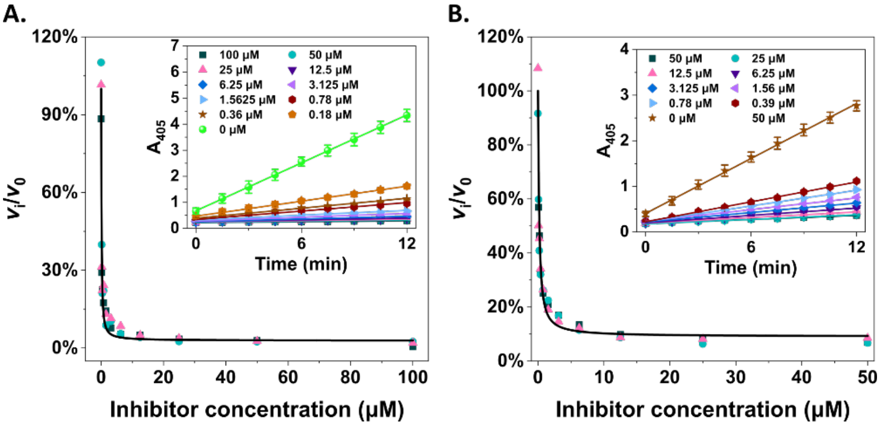


**Fig. S8** Inhibition curves of (A) cyclic-ISO-ERWGHPraFIK and (B) cyclic-ISO-ERWGHDFIK to PaAP.

Inhibition curves of (A) cyclic-ISO-ERWGHPraFIK and (B) cyclic-ISO-ERWGHDFIK against PaAP were fitted to a quadratic equation (Equation 3, fit shown in black). The insets show the corresponding reaction progress curves used to determine initial reaction rates, and error bars represent the standard error of three technical replicates.

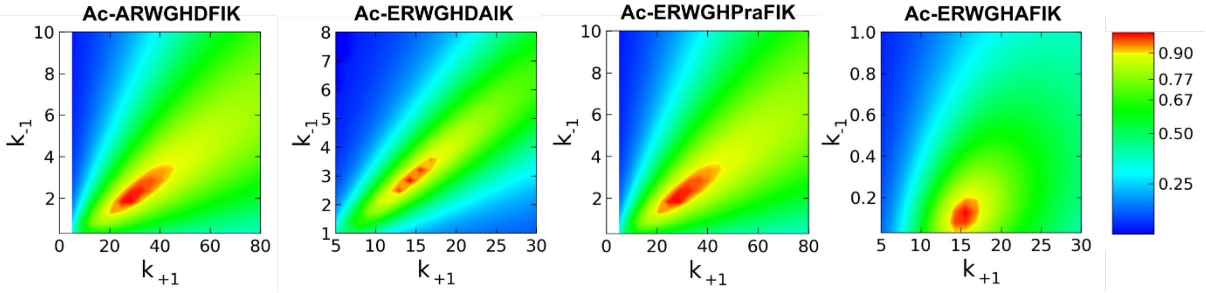


**Fig. S9** FitSpace error analysis of association and dissociation rate constants for four linear peptide inhibitors binding to PaAP.

Fluorescence data from the first 2 seconds monitored using a stopped-flow spectrofluorometer was globally fitted into a single-step binding model (Figure 5A) to estimate the association rate constant ($k_{on}$) and dissociation rate constant ($k_{off}$) listed in Table 3. FitSpace error analysis was performed to evaluate how well these kinetic parameters are constrained by the experimental data.

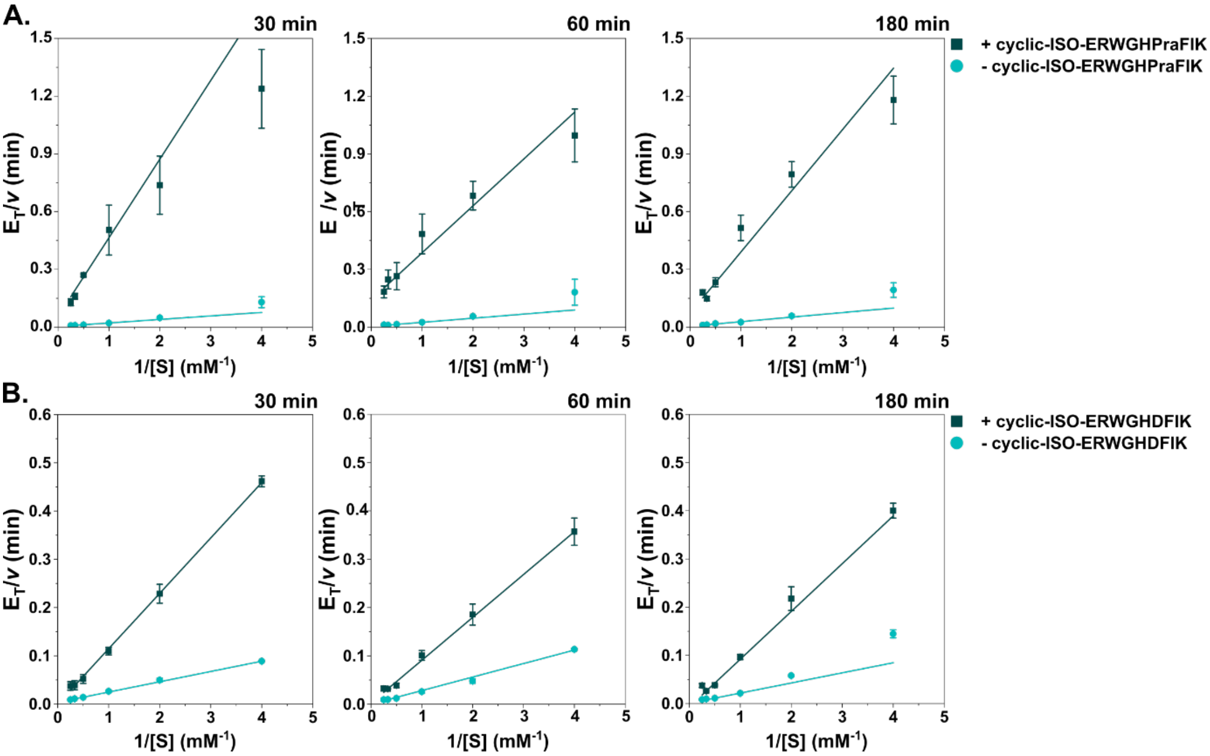



**Fig. S10** Lineweaver-Burk plots of PaAP activity after preincubation with cyclic-peptide inhibitors.

PaAP was preincubated in the presence or absence of (A) cyclic-ISO-ERWGHPraFIK or (B) cyclic-ISO-ERWGHDFIK for 30, 60, and 180 min, followed by a 100-fold dilution into reaction buffer and measuring its activity at different substrate concentrations. The initial reaction rate was normalised to protein concentrations determined by Bradford assay. All experiments were conducted with three technical replicates.

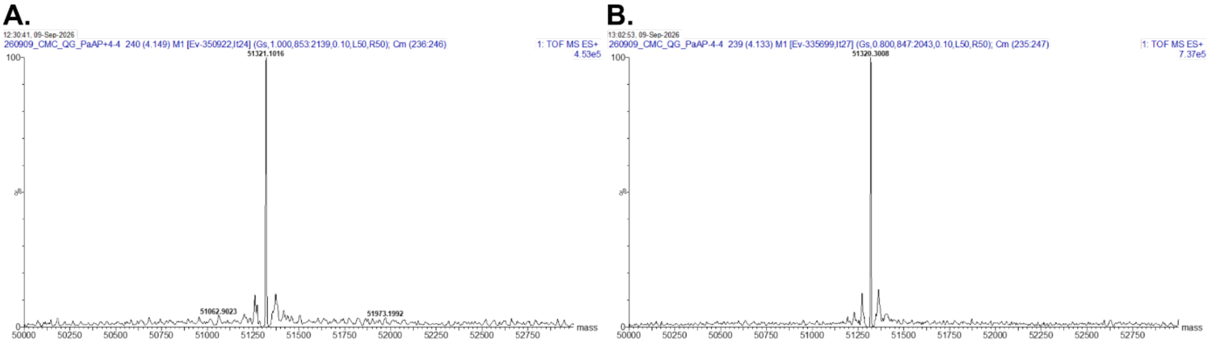


**Fig. S11** Intact-protein mass spectra of PaAP following preincubation with cyclic-ISO-ERWGHPraFIK.

Mass spectra of PaAP following the preincubation (A) with and (B) without cyclic-ISO-ERWGHPraFIK. No detectable change in the molecular mass of PaAP was observed following preincubation.

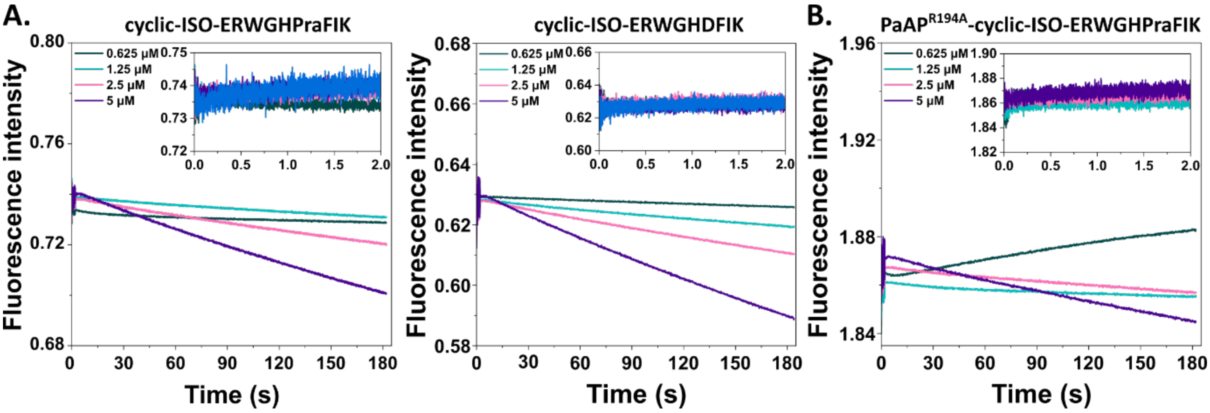


**Fig. S12** Stopped-flow fluorescence measurements of the interaction between the cyclic peptide inhibitor and the wild-type PaAP as well as PaAP R194A mutant. Fluorescence traces recorded over 180 s following rapid mixing of (A) buffer with cyclic-ISO-ERWGHPraFIK (left) and cyclic-ISO-ERWGHDFIK (right), and (B) PaAP R194A mutant with cyclic-ISO-ERWGHPraFIK. Fluorescence traces were vertically offset for visualisation. The inset shows the corresponding fluorescence during the first 2 s after mixing. Each trace is an averaged trace from three injections.

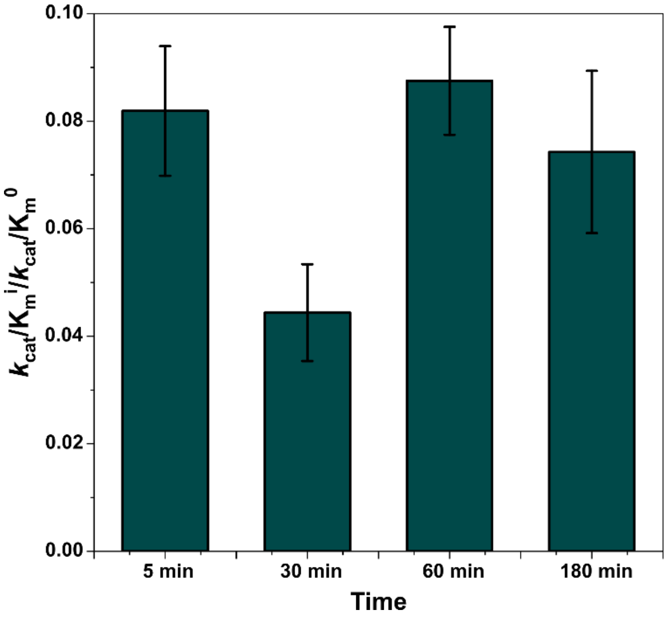


**Fig. S13** Preincubation with cyclic-ISO-ERWGHPraFIK reduced the activity of PaAP. The ratio of $k_{cat}/K_m$ with and without preincubating with cyclic-ISO-ERWGHPraFIK was determined by Lineweaver-Burk plot.

**cyclic-ISO-ERWGHDFIK:**

#### Model 1: One step binding

Model:

$$E + I \underset{k_{-1}}{\overset{k_1}{\rightleftharpoons}} EI$$

| Parameters | Best fitted value | Lower boundary | Upper boundary |
| --- | --- | --- | --- |
| $k_1$ ($10^{-3}\ s^{-1}$) | 2.3 | 1.6 | 2.8 |
| $k_{-1}$ ($10^{-3}\ s^{-1}$) | 3.8 | 3.8 | 6.9 |

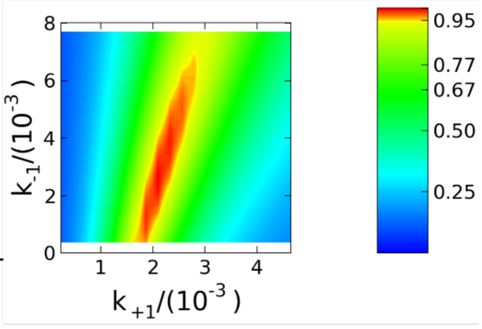


#### Model 2: Induced fit

Model:

$$E + I \underset{k_{-1}}{\overset{k_1}{\rightleftharpoons}} EI \underset{k_{-2}}{\overset{k_2}{\rightleftharpoons}} EI^*$$

| Parameters | Best fitted value | Lower boundary | Upper boundary |
| --- | --- | --- | --- |
| $k_1$ ($s^{-1}$) | 1.5 ± 0.1 | 1.0 | 2.7 |
| $k_{-1}$ ($s^{-1}$) | 7.8 ± 0.1 | 4.9 | 14 |
| $k_2$ ($10^{-3}\ \mu M^{-1} \cdot s^{-1}$) | 1.7 | 1.7 | 2.2 |
| $k_{-2}$ ($10^{-2}\ S^{-1}$) | 1.0 | 0.9 | 1.5 |

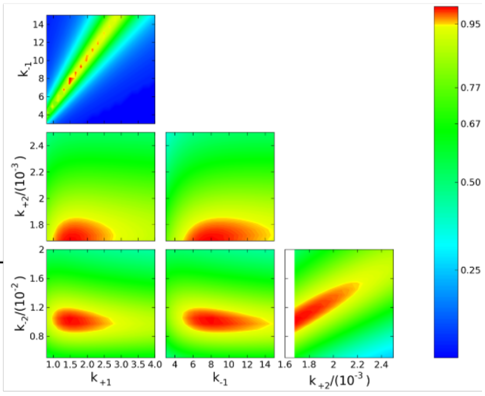


#### Model 3: Conformational selection

Model:

$$E^* \underset{k_{-1}}{\overset{k_1}{\rightleftharpoons}} E + I \underset{k_{-2}}{\overset{k_2}{\rightleftharpoons}} EI$$

| Parameters | Best fitted value | Lower boundary | Upper boundary |
| --- | --- | --- | --- |
| $k_1$ ($10^{-3}\ s^{-1}$) | 5.4 | 5.1 | 5.7 |
| $k_{-1}$ ($10^{-2}\ s^{-1}$) | 2.6 | 2.6 | 2.8 |
| $k_2$ ($\mu M^{-1} \cdot s^{-1}$) | 3.5 ± 0.1 | 2.8 | 5.1 |
| $k_{-2}$ ($s^{-1}$) | 2.7 ± 0.1 | 2.1 | 3.9 |

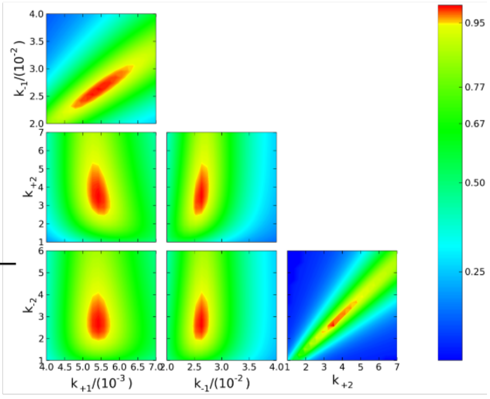


#### Model 4: Conformational selection + induced fit

Model:

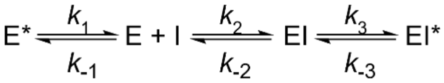


| Parameters | Best fitted value | Lower boundary | Upper boundary |
| --- | --- | --- | --- |
| $k_r$ ($10^{-3}$ $s^{-1}$) | 3.6 | 3.3 | 4.9 |
| $k_{-r}$ ($10^{-2}$ $s^{-1}$) | 3.3 | 2.6 | 4.1 |
| $k_1$ ($\mu M^{-1} \cdot s^{-1}$) | 3.8 ± 0.1 | 2.8 | 5.7 |
| $k_{-1}$ ($s^{-1}$) | 3.1 ± 0.1 | 2.2 | 5.0 |
| $k_2$ ($10^{-2}$ $\mu M^{-1} \cdot s^{-1}$) | 6.0 | 1.6 | 19 |
| $k_{-2}$ ($10^{-1}$ $s^{-1}$) | 2.1 ± 0.1 | 0.1 | 0.6 |

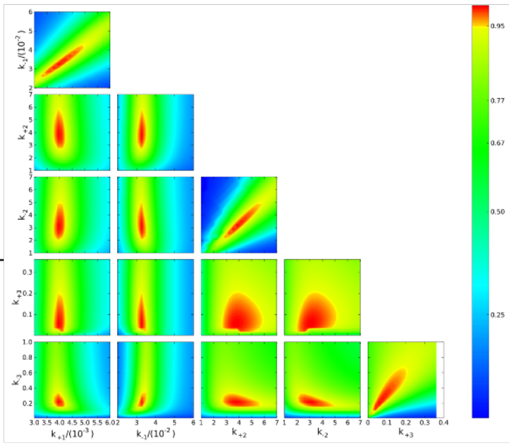


#### Model 5: Conformational selection + nonspecific binding

Model:

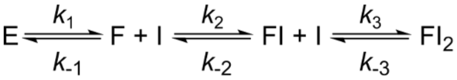


| Parameters | Best fitted value | Lower boundary | Upper boundary |
| --- | --- | --- | --- |
| $k_r$ ($10^{-3}$ $s^{-1}$) | 0.003 | 0.002 | 0.005 |
| $k_{-r}$ ($s^{-1}$) | 0.04 | 0.03 | 0.05 |
| $k_1$ ($\mu M^{-1} \cdot s^{-1}$) | 7.1 ± 0.1 | 5.4 | 10.2 |
| $k_{-1}$ ($s^{-1}$) | 0.26 ± 0.01 | 0.12 | 0.51 |
| $k_2$ ($10^{-4}$ $\mu M^{-1} \cdot s^{-1}$) | 2.4 | 2.2 | 3.0 |
| $k_{-2}$ ($10^{-4}$ $s^{-1}$) | 8.2 | $10^{-3}$ | 47 |

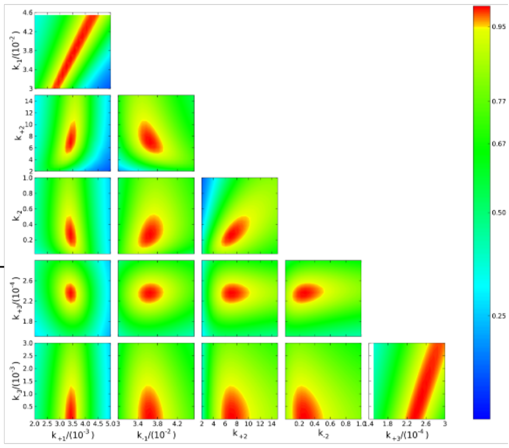


#### Model 6: Conformational selection + high- and low- affinity binding

Model:

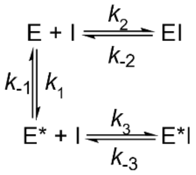


| Parameters | Best fitted value | Lower boundary | Upper boundary |
| --- | --- | --- | --- |
| $k_r$ ($10^{-2}$ $s^{-1}$) | 2.6 | 2.2 | 3.1 |
| $k_{-r}$ ($10^{-3}$ $s^{-1}$) | 3.3 | 2.8 | 3.9 |
| $k_1$ ($\mu M^{-1} \cdot s^{-1}$) | 3.7 ± 0.1 | 3.0 | 4.7 |
| $k_{-1}$ ($s^{-1}$) | 2.5 ± 0.1 | 2.0 | 3.2 |
| $k_2$ ($10^{-4}$ $\mu M^{-1} \cdot s^{-1}$) | 6.7 | 2.3 | 13 |
| $k_{-2}$ ($10^{-1}$ $s^{-1}$) | 1.3 ± 0.1 | 0.5 | 3.2 |

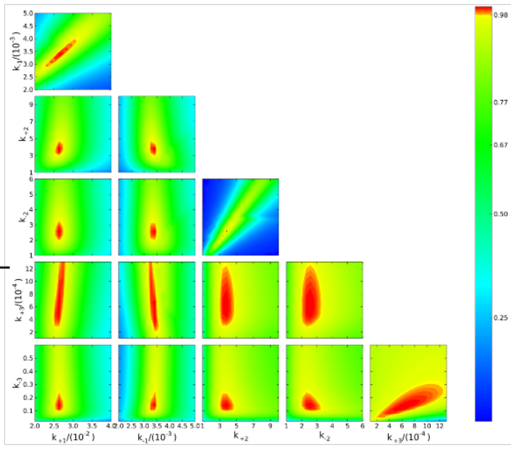


### cyclic-ISO-ERWGHPraFIK:

#### Model 1: One step binding

Model:

$$E + I \underset{k_{-1}}{\overset{k_1}{\rightleftharpoons}} EI$$

| Parameters | Best fitted value | Lower boundary | Upper boundary |
| --- | --- | --- | --- |
| $k_1$ ($10^{-3}$ $s^{-1}$) | 3.2 | 2.6 | 3.5 |
| $k_{-1}$ ($10^{-2}$ $s^{-1}$) | 1.6 | 1.1 | 2.0 |

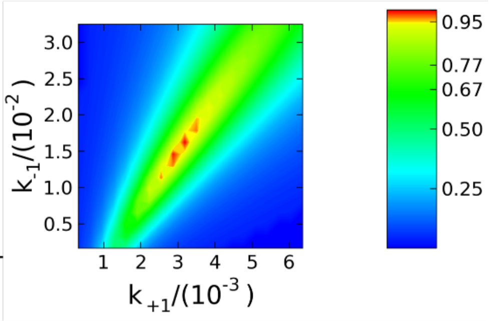


#### Model 2: Induced fit

Model:

$$E + I \underset{k_{-1}}{\overset{k_1}{\rightleftharpoons}} EI \underset{k_{-2}}{\overset{k_2}{\rightleftharpoons}} EI^*$$

| Parameters | Best fitted value | Lower boundary | Upper boundary |
| --- | --- | --- | --- |
| $k_1$ ($10^{-1}$ $s^{-1}$) | 2.2 ± 0.1 | 1.5 | 3.9 |
| $k_{-1}$ ($s^{-1}$) | 1.9 ± 0.1 | 1.0 | 3.8 |
| $k_2$ ($10^{-3}$ $\mu M^{-1} \cdot s^{-1}$) | 2.4 | 1.6 | 3.1 |
| $k_{-2}$ ($10^{-2}$ $S^{-1}$) | 2.2 | 1.8 | 2.7 |

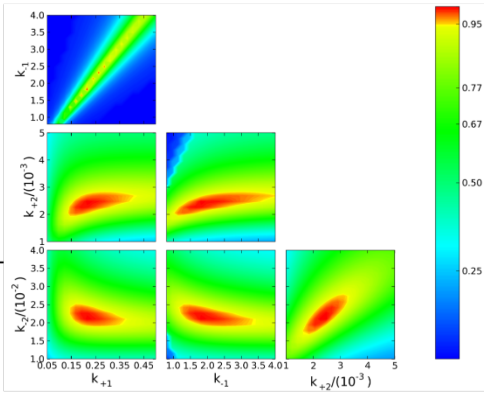


#### Model 3: Conformational selection

Model:

$$E^* \underset{k_{-1}}{\overset{k_1}{\rightleftharpoons}} E + I \underset{k_{-2}}{\overset{k_2}{\rightleftharpoons}} EI$$

| Parameters | Best fitted value | Lower boundary | Upper boundary |
| --- | --- | --- | --- |
| $k_r$ ($10^{-2}$ $s^{-1}$) | 1.6 | 1.5 | 1.9 |
| $k_{-r}$ ($10^{-1}$ $s^{-1}$) | 1.0 ± 0.1 | 0.9 | 1.2 |
| $k_1$ ($\mu M^{-1} \cdot s^{-1}$) | 8.1 ± 0.2 | 5.0 | 14 |
| $k_{-1}$ ($s^{-1}$) | 1.9 | 1.2 | 3.1 |

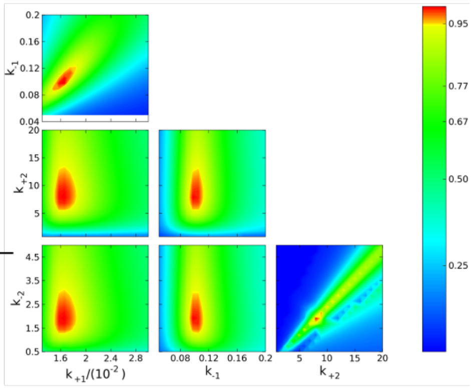


#### Model 4: Conformational selection + induced fit

Model:

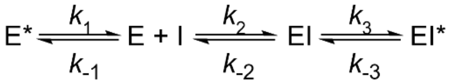


| Parameters | Best fitted value | Lower boundary | Upper boundary |
| --- | --- | --- | --- |
| $k_r$ ($10^{-3}$ $s^{-1}$) | 10 | 8.8 | 11 |
| $k_{-r}$ ($10^{-2}$ $s^{-1}$) | 3.3 | 2.8 | 3.9 |
| $k_1$ ($\mu M^{-1} \cdot s^{-1}$) | 20 ± 1 | 14 | 31 |
| $k_{-1}$ ($s^{-1}$) | 8.6 ± 0.1 | 6.0 | 13 |
| $k_2$ ($10^{-2}$ $s^{-1}$) | 3.6 | 2.9 | 4.7 |
| $k_{-2}$ ($10^{-1}$ $s^{-1}$) | 3.6 ± 0.1 | 3.0 | 4.2 |

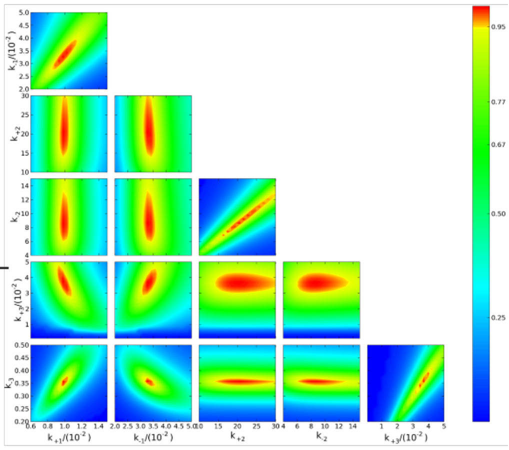


#### Model 5: Conformational selection + nonspecific binding

Model:

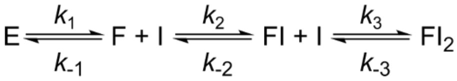


| Parameters | Best fitted value | Lower boundary | Upper boundary |
| --- | --- | --- | --- |
| $k_r$ ($s^{-1}$) | 0.008 | 0.008 | 0.009 |
| $k_{-r}$ ($10^{-2}$ $s^{-1}$) | 1.6 | 1.5 | 1.8 |
| $k_1$ ($\mu M^{-1} \cdot s^{-1}$) | 8.3 ± 0.1 | 6.2 | 11.5 |
| $k_{-1}$ ($s^{-1}$) | 4.1 ± 0.1 | 3.0 | 5.9 |
| $k_2$ ($\mu M^{-1} \cdot s^{-1}$) | 0.08 | 0.07 | 0.09 |
| $k_{-2}$ ($s^{-1}$) | 0.06 | 0.05 | 0.07 |

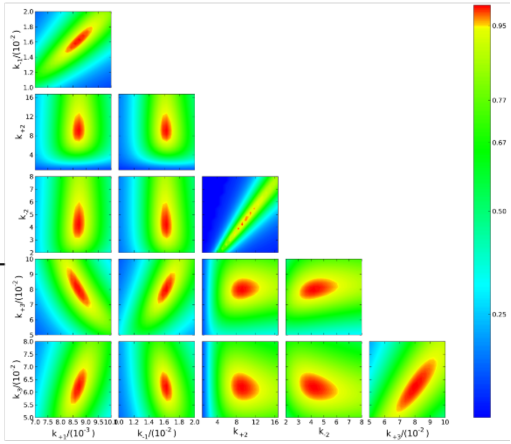


#### Model 6: Conformational selection + high- and low- affinity binding

Model:

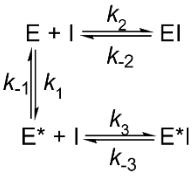


| Parameters | Best fitted value | Lower boundary | Upper boundary |
| --- | --- | --- | --- |
| $k_r$ ($10^{-3}$ $s^{-1}$) | 2.4 | 2.2 | 2.7 |
| $k_{-r}$ ($10^{-2}$ $s^{-1}$) | 9.4 | 8.3 | 11 |
| $k_1$ ($10^{-2}$ $\mu M^{-1} \cdot s^{-1}$) | 5.5 | 4.1 | 7.4 |
| $k_{-1}$ ($10^{-1}$ $s^{-1}$) | 1.6 ± 0.1 | 1.1 | 2.2 |
| $k_2$ ($\mu M^{-1} \cdot s^{-1}$) | 14.6 ± 0.2 | 10.9 | 20.9 |
| $k_{-2}$ ($s^{-1}$) | 7.4 ± 0.1 | 5.5 | 11 |

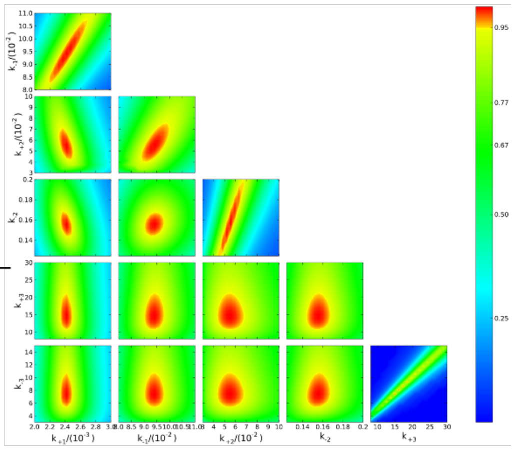


**Fig. S14** FitSpace analysis and fitted values of microscopic kinetic parameters for six inhibition models.

The kinetic scheme best fitted value, and corresponding upper and lower boundaries obtained from FitSpace error analysis are shown for six alternative models describing the interaction of cyclic-ISO-ERWGHDFIK and cyclic-ISO-ERWGHPraFIK. The red contour in FitSpace error analysis represented a set of parameters with $Chi^2$ threshold of 0.95 compared with the $Chi^2$ of the fitted curve. Where standard errors could not be estimated by KinTek Explorer, only the best fitted value was reported.
